# Androgen receptor-mediated chromatin interactions regulate myogenesis

**DOI:** 10.64898/2026.12.08.772302

**Authors:** Bowen Hou, Yao Hua, Ruipeng Yang, Ruimin Ren, Zhelun Peng, Dingxiao Zhang, Cong Tao, Heng Wang

**Affiliations:** College of Animal Science, Shandong Provincial Key Laboratory for Animal Germplasm Innovation & Utilization, Shandong Agricultural University, Taian, China; School of Biomedical Sciences, Hunan University, Changsha, China; Institute of Animal Science, Chinese Academy of Agricultural Sciences, Beijing, China

**Keywords:** androgen receptor, skeletal muscle, 3D chromatin interaction

## Abstract

Androgens are steroid hormones primarily regulate male sexual physiology, but also exert important effects on skeletal muscle. These effects are mediated by the androgen receptor (AR), a ligand-activated nuclear receptor, whose genomic functions during myogenesis remain incompletely understood. Here we used a pig model and primary porcine myoblasts to investigate AR-mediated higher-order chromatin regulation. Castration impaired muscle growth in pigs and androgen treatment promoted myoblast proliferation and differentiation. Mechanistically, ligand-activated AR predominantly bind to distal regions of chromatin to activate enhancers and serve as an architectural protein to directly establish long-range chromatin interactions to instruct myogenic gene expression. In the absence of androgen, the AR is unable to bind to chromatin. However, an engineered porcine AR variant lacking the ligand-binding domain retained chromatin-binding and transcriptional activities, and can mitigate the myogenic defects caused by androgen depletion. Together, AR-mediated long-range chromatin interactions could direct muscle cell proliferation and differentiation, and constitutively active AR variant could enhance myogenesis in the absence of androgen.

**Significance Statement:** Androgens are essential for maintaining skeletal muscle growth and function, but how androgen signals control muscle gene expression remains poorly understood. This work reveals an important link between androgen receptor activity, three-dimensional chromatin organization, and myogenic regulation. It therefore advances our understanding of how endocrine signals are translated into coordinated transcriptional programs in skeletal muscle. Moreover, the engineered androgen-independent receptor provides proof of concept for maintaining beneficial androgen receptor activity under androgen-deficient conditions. These findings may inform future strategies to alleviate muscle loss associated with aging, androgen-deprivation therapy, and livestock castration.

**Graphical Abstract:** 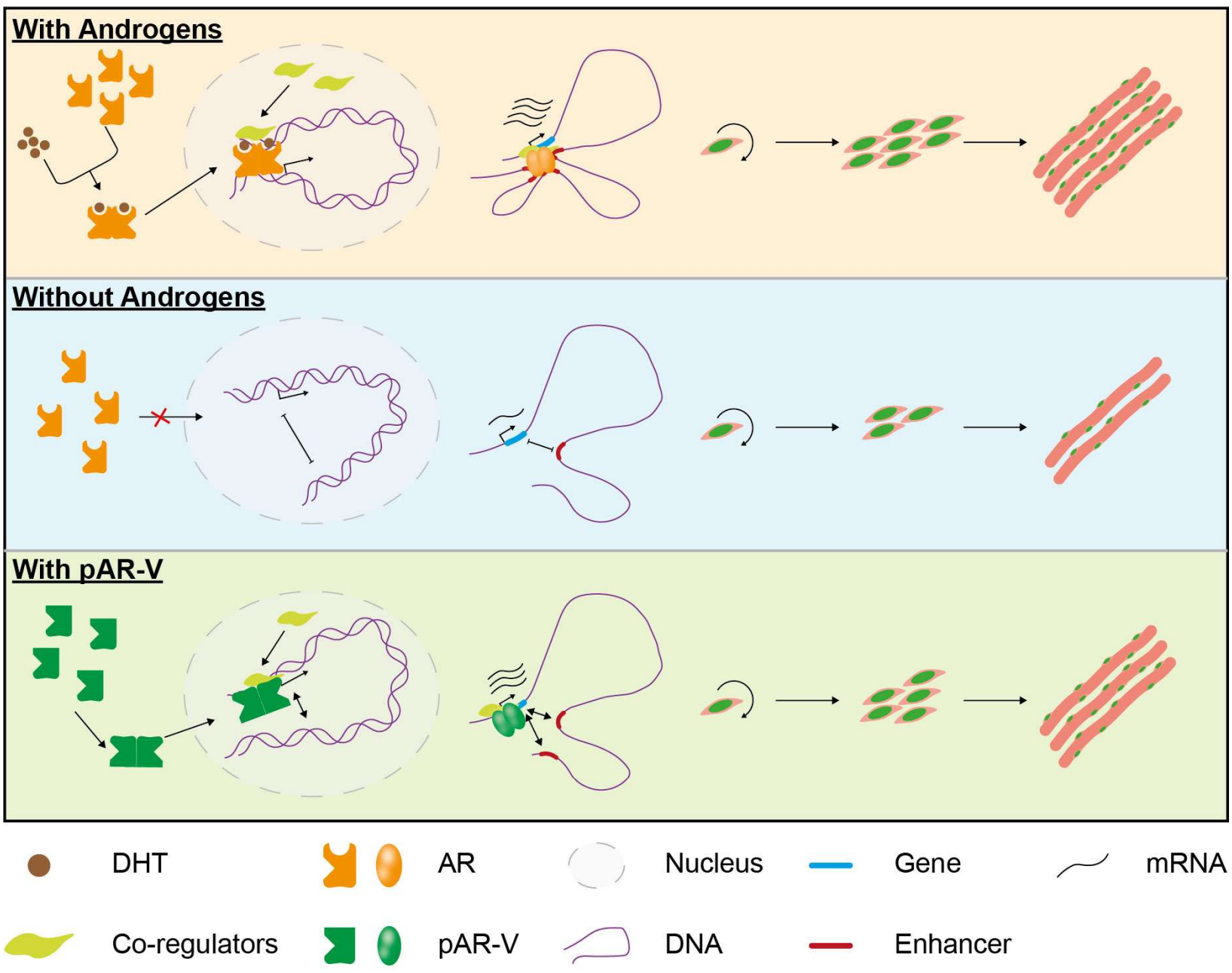

## Introduction

Androgens are cholesterol-derived steroid hormones produced mainly by the testes under hypothalamic-pituitary control^1^. In addition to regulating male sexual development, they influence the development and metabolism of multiple somatic tissues, including skeletal muscle and adipose tissue. Consequently, androgen deprivation, such as castration, can cause muscle atrophy and excessive fat deposition ^2–4^. Androgens act primarily through the androgen receptor (AR), a ligand-activated nuclear receptor expressed in multiple tissues^5,6^. In the absence of ligand, AR is retained in the cytoplasm by heat-shock proteins. Testosterone or its metabolite dihydrotestosterone (DHT), induces AR conformational changes, nuclear translocation, dimerization, and binding to androgen response elements (ARE) in DNA, thereby activating or repressing target genes^7–9^. The ligand-dependent nuclear receptors, such as AR, were implicated in enhancing already-existing enhancer-promoter interactions in prostate cancer cells^10^. Although AR signaling has been extensively studied in male reproductive system, its genome-wide binding and associated higher-order chromatin organization in non-reproductive tissues, particularly skeletal muscle, remain incompletely understood.

Skeletal muscle constitutes approximately half of adult mammalian body mass and is essential for nutrient storage, energy utilization, and locomotion. These functions are regulated by androgen signaling through AR expressed in both muscle stem cells and myofibers^11^. Specifically, androgens act through AR to exert multitude of effects, ranging from increased muscle mass and strength to the regulation of muscle fiber type composition, contraction and metabolic functions^5,12,13^. Despite its established importance, the genomic mechanisms underlying these effects remain incompletely understood. For instance, in the elderly individuals or patients with prostate cancer undergoing androgen deprivation therapy (ADT), where androgen levels are greatly reduced, the skeletal muscle homeostasis and function are severely compromised, resulting in muscle atrophy and reduced quality of life^14^. Restoring muscle function following androgen depletion therefore remains an important challenge.

In the prostate, androgen-activated AR is essential for normal physiology but also contributes to the development and progression of prostate cancer^15^. Consequently, AR is the primary target for endocrine therapy in prostate cancer treatment. The ADT-(i.e., chemical castration) has been commonly practiced to suspend the AR activity, thereby suppressing cancer gene expression and tumor growth. However, nearly all tumors eventually develop androgen independence and progress to the castration-resistant prostate cancer (CRPC) frequently through restoration of constitutive AR activation despite low androgen levels^15^. Elucidating the mechanisms underlying ligand-independent AR activation in CRPC is therefore critical for developing therapies that more effectively inhibit AR signaling and limit tumor progression. Nevertheless, if applicable, constitutively active AR in skeletal muscle might help maintain muscle growth and alleviate atrophy under androgen-depleted conditions. In the pig industry, males are typically castrated early in puberty to prevent boar taint and aggressive behavior^16^. As a consequence, muscle development in castrated boars is compromised, leading to significant loss in lean muscle production^17,18^. Therefore, the mechanisms by which AR regulates skeletal muscle and the potential strategies for maintaining muscle growth under reduced androgen levels warrant further investigation.

In this study, we illustrate the AR chromatin binding features in pig muscle, revealing that AR directly establishes long-range 3D chromatin interactions to instruct muscle gene expression. Without androgen, the AR is unable to bind to chromatin to support muscle growth. However, a shorter variant of AR lacking the ligand binding domain (LBD) can still bind to the same chromatin regions to promote muscle cell proliferation and differentiation. These findings provide new insights into potential strategies for rescuing muscle growth in castrated farm animals as well as combating muscle atrophy in human medicine.

## Results

### Castration impairs the muscle development in pigs

To investigate the function of androgen on porcine muscle growth, surgical castration was conducted in full-sibling male Yorkshire pigs. The animals were castrated at 3 months of age and continue to grow until adult. Intriguingly, no significant difference in body weight was observed between the castrated and sham-operated pigs throughout the whole rearing period. Ultrasound measurements of fat and muscle tissues in live animals revealed that castrated pigs had significantly greater backfat thickness and a smaller longissimus dorsi muscle area (Figure 1A), indicating compromised skeletal muscle growth and enhanced adipose accumulation following castration. Upon slaughter, the major androgen-sensitive tissues, including the prostate and levator ani muscles, were dramatically reduced in size and appearance (Figure 1B), confirming the on-target effects of castration. Thus, castration-induced androgen deprivation in pigs resulted in prostate regression, impaired muscle development, and excessive adipose tissue growth.

**Figure 1.**
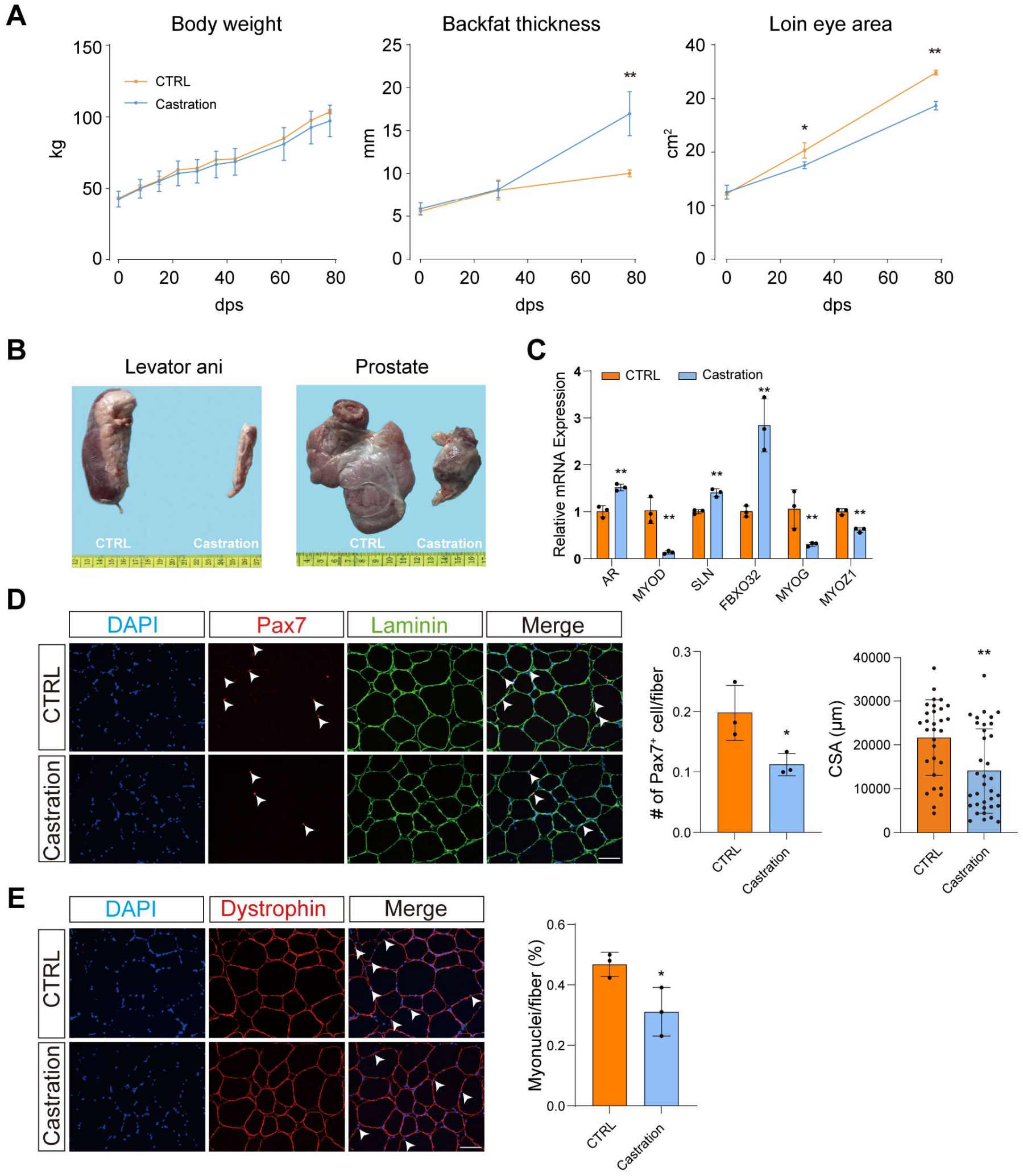
Castration impaired muscle development in pigs. (A) The body weight, backfat thickness and longissimus dorsi muscle area of the castrated and control (CTRL) animals. dps: days post-surgery. (B) The levator ani (left) muscle and prostate (right) were dramatically reduced in castrated animals. (C) The mRNA expression levels of representative muscle genes in longissimus dorsi muscle. (D) Representative immunofluorescence staining for PAX7 and Laminin in longissimus dorsi muscle. Arrowheads indicate the muscle stem cell (left); scale bars, 100μm. Quantification of muscle stem cell and cross-sectional area of myofibers in immunofluorescence staining image (right). n=3 replicates for each group (left). (E) Immunofluorescence staining for Dystrophin in longissimus dorsi muscle. Arrowheads indicate the myonuclei (left); scale bars, 100μm. Quantification of myonuclei in immunofluorescence staining image (right). n=3 replicates for each group. Data are mean ± sd.; *p<0.05; **p<0.01; ***p<0.001 by unpaired two-tailed t-test.

Since the lean muscle production is the pre-requisite economic trait in pig industry, we set out to investigate the molecular and cellular mechanisms underlying the weakened skeletal muscle caused by androgen deprivation. The skeletal muscle tissues were collected and subjected to immunofluorescence and RT-qPCR analysis. Interestingly, the mRNA expression of androgen receptor was even slightly elevated in castration animals, which was consistent with previous study^19^. As expected, the expression of key myogenic differentiation and muscle structure genes such as MYOD, MYOG and MYOZ1 were significantly reduced in the castrated group. Conversely, genes associated with muscle atrophy and ubiquitination, namely SLN and FBXO32, were significantly upregulated in castrated animals (Figure 1C), indicating certain degree of muscle degradation was induced and may contribute to the impaired muscle development upon castration.

The immunofluorescence staining of longissimus dorsi muscle also confirmed that the castration caused the reduction of muscle size in pigs, as evidenced by the decreased cross-sectional area (CSA) of myofibers (Figure 1D). Notably, the number of Pax7+ muscle stem cells was significantly lower in the castrated group than the sham group (Figure 1D). Additionally, there were fewer myonuclei within the myofibers of the castrated animals (Figure 1E), indicating that castration may inhibit the muscle stem cell proliferation and the subsequent fusion of these stem cells into the muscle fibers. Further analysis of other muscle types such as biceps femoris (Figure S1A-B), confirmed that castration-induced androgen deficiency result in reduced muscle size, smaller myofibers and a lower number of muscle stem cells.

### Androgen enhance pig myoblast proliferation and differentiation

To investigate how androgen regulates porcine muscle growth, we cultured primary muscle stem cell-derived myoblasts from piglets (Figure S2A) and treated them with dihydrotestosterone (DHT), a potent androgen. The charcoal:dextran stripped fetal bovine serum was used to abolish the hormone interference from the serum. We found the DHT significantly increased cell proliferation as measured by the EdU incorporation (Figure 2A), and reduced the expression of the cell-cycle inhibitor P21 (Figure 2B). In addition, the myogenic differentiation was dramatically enhanced upon DHT treatment as shown by the myosin heavy chain (MHC) staining and differentiation index (Figure 2C). Hence, the androgen could stimulate myoblasts proliferation and differentiation.

**Figure 2.**
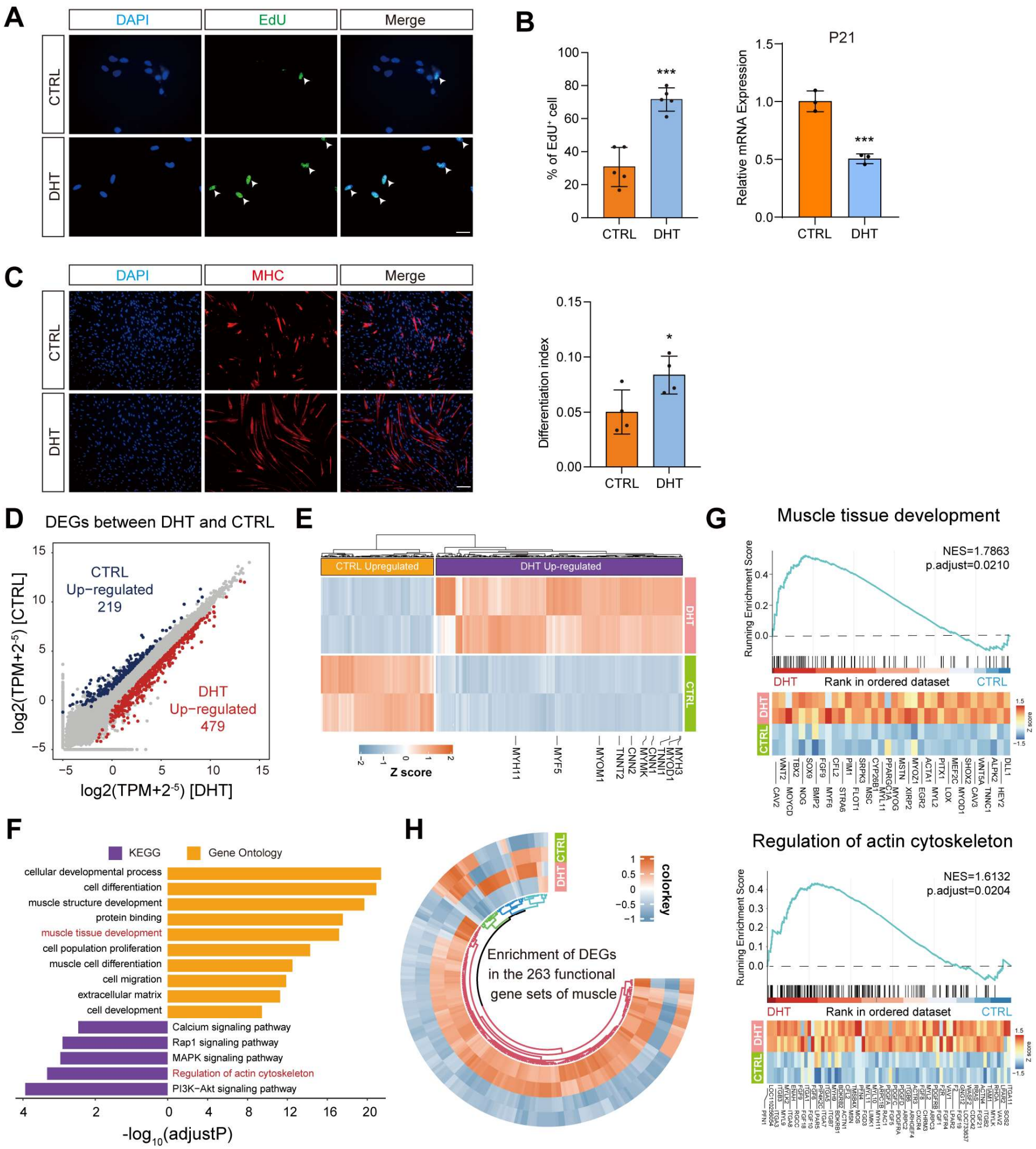
Androgen stimulate pig muscle stem cell proliferation and differentiation. (A) EdU staining in muscle stem cells 2 days after DHT treatment. Arrowheads indicate the EdU+ muscle stem cells. Scale bar, 20μm. (B) Quantification of EdU+ muscle stem cells (left) and the mRNA expression of P21 (right). n=5 replicates for each group (left). (C) Immunofluorescence staining for myosin heavy chain (MHC) 4 days after myogenic differentiation (left). Differentiation index was calculated by MHC+ cells/ total cells (right). Scale bar, 100μm. n=4 replicates for each group. (D) The distribution of differentially expressed genes (DEGs). Red and blue dots represent significant up-regulated genes in DHT or control cells, respectively. (E) Hierarchical clustering heatmap of DEGs and representative muscle genes. (F) Gene Ontology and KEGG pathway enrichment analysis for DEGs show that “muscle tissue development” and “regulation of actin cytoskeleton” were enriched. (G) Gene set enrichment analysis (GSEA) indicated a positive enrichment of two muscle-related processes (‘muscle tissue development’ and ‘Regulation of actin cytoskeleton’) after DHT stimulation. The heatmaps shown in the lower panel represent the expression level of the leading-edge gene sets. NES, Normalized Enrichment Score. (H) Gene set variation analysis (GSVA) indicates the enrichment of the muscle-related processes upon DHT stimulation. Each line represents one biological process.

Next, we analyzed the gene expression patterns of DHT-treated and control cells during myogenic differentiation by transcriptome sequencing. After verifying the quality of transcriptome data (Figure S2B, C), a total of 698 differentially expressed genes (DEGs) were identified using false discovery rate (FDR) < 0.05 and |log2(fold change) | ≥1 as cutoffs (Figure 2D). Of these, 479 genes were upregulated, and 219 genes were downregulated in response to DHT treatment. Genes associated with myogenic differentiation, such as *MYOD* and *MYF5*, as well as muscle structural factors like MYMK and MYOM, were highly expressed in the DHT-treated cells, consistent with our animal experiments (Figure 2E). Notably, KEGG and GO enrichment analysis demonstrated that the DHT-upregulated genes were primarily associated with processes and signaling pathways related to myogenesis, including muscle structure development, muscle tissue development, regulation of actin cytoskeleton and so on (Figure 2F). These findings were further supported by Gene Set Enrichment Analysis (GSEA), which confirmed significant positive enrichment in these biological processes (Figure 2G). Additionally, an examination of muscle-related pathways showed that the majority of the 263 muscle-related pathways exhibited differential activity between DHT-treated and control cells, highlighting the substantial impact of androgens on muscle-related pathway expression (Figure 2H). Overall, our in vivo and in vitro data suggested that in pigs the androgen deficiency induces muscle atrophy; whereas androgen addition promotes myogenesis through upregulation of muscle-related genes.

### Androgen regulate myogenic gene expression through the AR-chromatin binding

The androgen typically activates AR, which is a nuclear receptor that upon hormone binding can translocate from cytoplasm into the nucleus to regulate gene expression. Next, we examined whether the positive effect of androgen on myogenic proliferation and differentiation is mediated via AR. The cells were treated with AR inhibitor enzalutamide (ENZA)^20^. We found the proliferation and differentiation of pig muscle stem cells were significantly reduced upon ENZA administration (Figure S3A, S3B, S3C), indicating that the AR is necessary for the proper muscle cell proliferation and differentiation. The classical genomic action of AR involves its binding to chromatin and the direct regulation of gene transcription. AR target genes are essential not only for the development of male reproductive tissues but also for maintaining male-associated characteristics in somatic tissues such as skeletal muscle^21^.

To characterize the genomic binding profile of AR, we performed ChIP-seq in differentiating primary porcine myoblasts expressing Flag-tagged AR (Figure S3D). After one day of DHT treatment, immunofluorescence staining confirmed the nuclear translocation of AR protein (Figure S3E). ChIP-seq was performed in two biological replicates, which showed good reproducibility (Figures S3F, S3G). We identified 10,986 AR-binding sites in DHT-treated cells, whereas very few sites were detected in untreated control cells (Figure 3A). Consistently, normalized ChIP-seq signals showed strong AR enrichment following DHT treatment but little enrichment in control cells (Figure 3B). These results indicate that androgen activation promotes AR nuclear translocation and chromatin binding, consistent with the classical genomic actions of ligand-activated nuclear receptors^22^.

**Figure 3.**
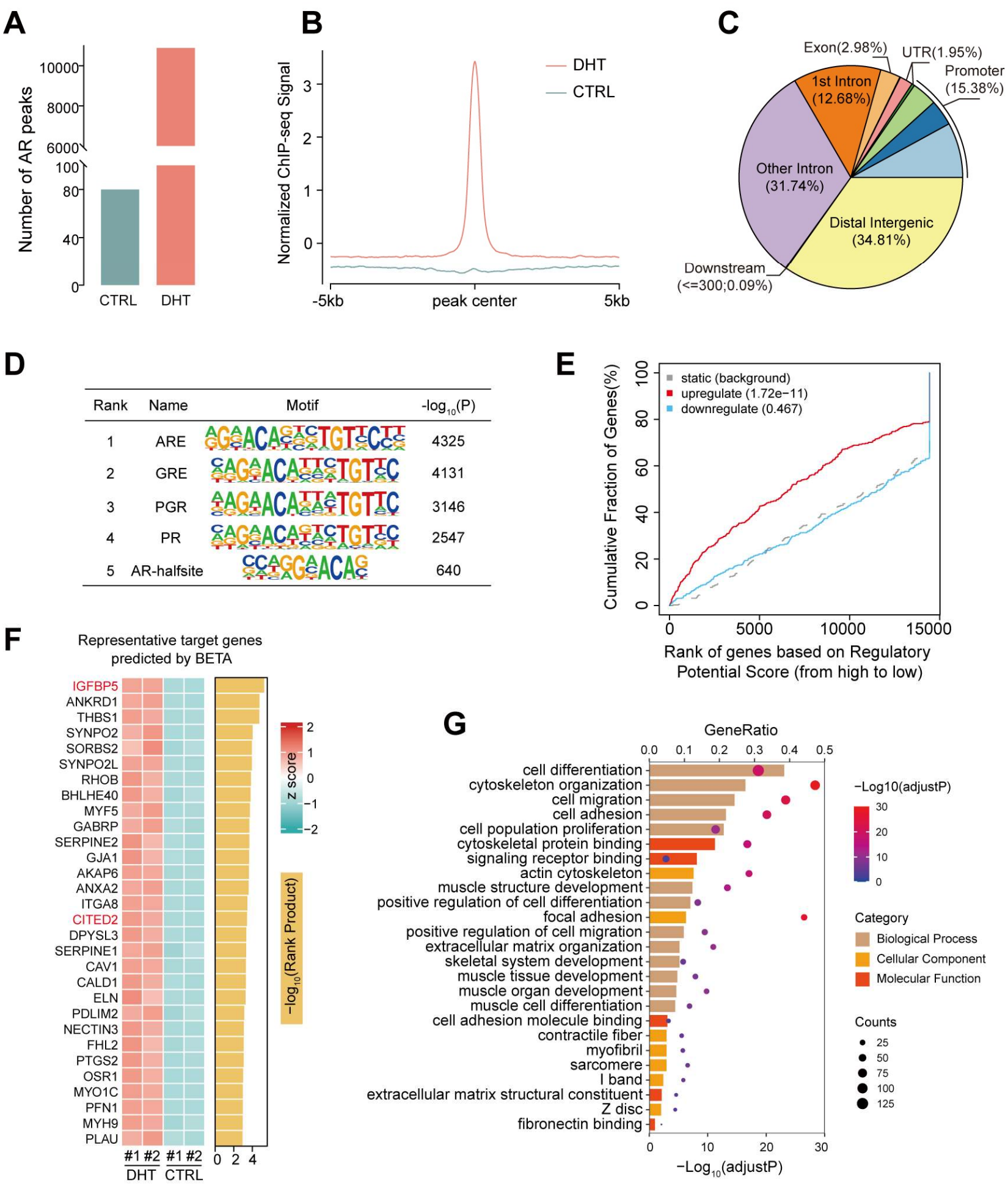
Androgen regulates myogenesis through the androgen receptor. (A) The number of genome-wide binding sites of AR in CTRL and DHT groups. (B) Average peak signal intensity in CTRL and DHT groups. (C) The distribution of AR binding sites in distinct genomic regions after DHT stimulation. (D) The top 5 enriched transcription factor motifs identified from AR binding sites of DHT group. (E) Activation or repressive function of AR in muscle cells predicted by Bind and Expression Target Analysis (BETA). The red and the blue lines represent the up-regulated and down-regulated genes upon DHT stimulation, respectively. The dashed line indicates genes that were not differentially expressed as background. P values represent the significance of the up- or down- group relative to the Static group as determined by the Kolmogorov-Smirnov test. (F) Representative AR target genes predicted by BETA. The scaled expression value (z-score) is plotted in red-turquoise color scale with red indicating high expression and blue indicating low expression. Bar plot showing the negative log10 of the rank product value, which can be interpreted as P values. (G) Functional enrichment analysis of AR target genes predicted by BETA.

Further peak annotation analysis revealed that only about 15% of the AR binding sites were located within 3kb of gene promoters, while more than 65% of the binding peaks were distributed at the distal intergenic and other intron regions (Figure 3C). Meanwhile, the motif analysis of AR peak regions showed enrichment of binding elements for several nuclear receptors, including AR itself, as well as glucocorticoid receptor (GR) and progesterone receptor (PR) (Figure 3D). These results confirm that in pig muscle, AR binds to conserved functional motifs of the nuclear receptor superfamily and that AR chromatin binding also requires the ligand interaction and activation.

Next, we investigated the transcriptional changes resulting from ligand-induced AR chromatin binding during myogenic differentiation. To achieve this, we performed a Binding and Expression Target Analysis (BETA) using the combined transcriptome and ChIP-seq data^23^. Our analysis revealed that AR binding significantly increased global gene expression levels (Figure 3E). The heatmap of BETA-predicted AR target genes indicated that gene expression was substantially higher in DHT-treated cells compared to control cells (Figure 3F). Functional enrichment analysis revealed that these genes are involved in biological processes including cell proliferation, differentiation, and muscle structure development (Figure 3G). Hence, the ligand-induced AR binding to the chromatin could activate the expression of genes critical for myogenesis.

### AR binds to the distal regulatory regions of chromatin to activate enhancers

Given that ligand-activated AR broadly altered gene expression in differentiating primary porcine myoblasts, we next investigated the genomic distribution of AR binding and its association with chromatin activity. AR-binding sites were predominantly located in distal genomic regions. Notably, more than 75% of androgen-upregulated genes were located over 10 kb from the nearest AR peak (Figure 4A), suggesting that AR may regulate these genes through distal regulatory elements.

**Figure 4.**
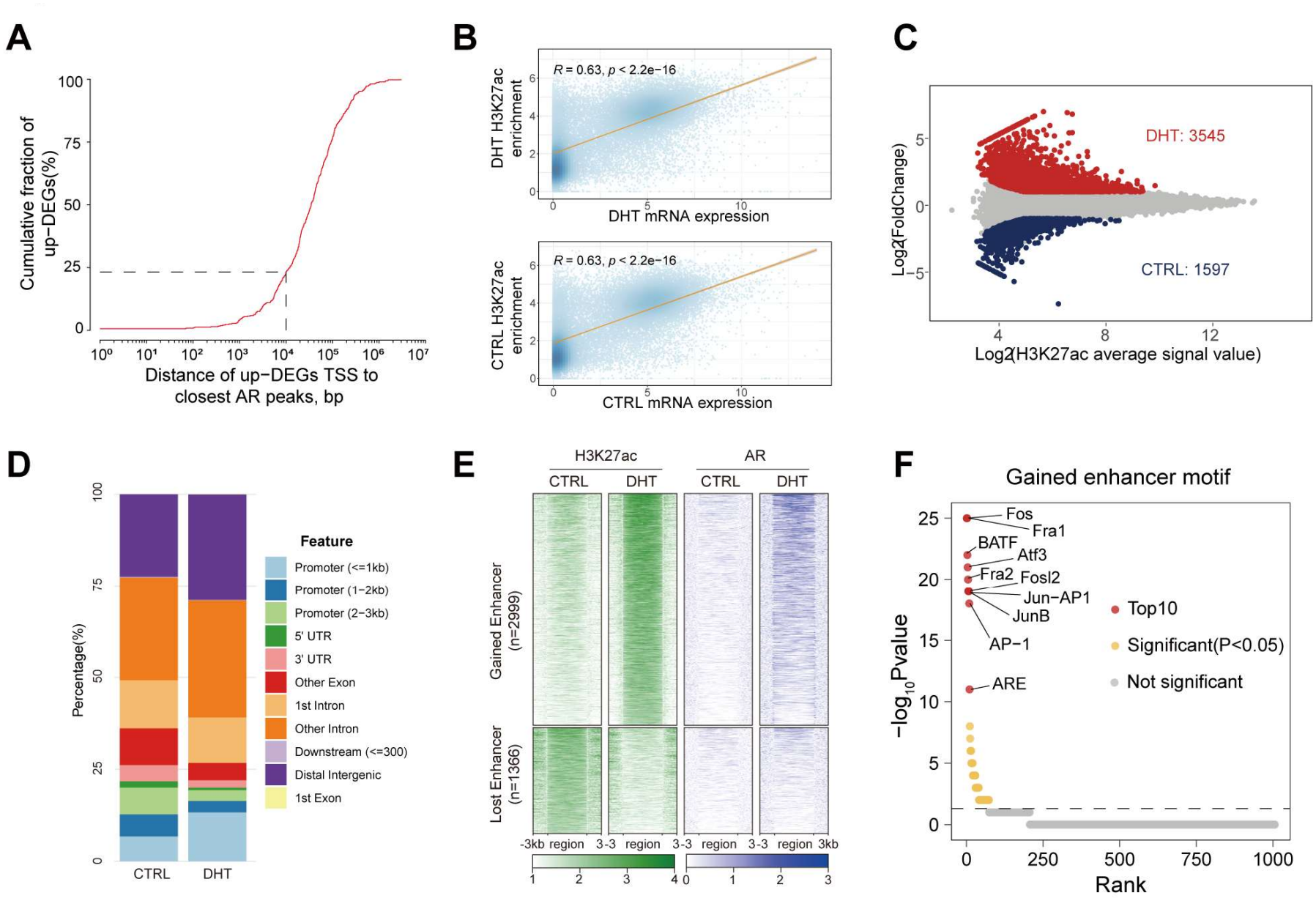
AR binds to the distal genomic regions to activate the enhancers. (A) Cumulative number of genes that up-regulated after DHT stimulation with an AR peak at indicated distances from their TSS. (B) Correlation analysis between gene expression and H3K27ac enrichment in CTRL and DHT groups. (C) MA plot showing the differentially modified H3K27ac regions between CTRL and DHT groups. Red and dark blue dots represent up-modified regions in DHT and CTRL cells, respectively. (D) Percentage of differentially H3K27ac modified regions distributed across different genomic regions. (E) Heatmap showing that, upon DHT treatment, both H3K27ac and AR were enriched in gained enhancers, but not in lost enhancers. (F) Enriched motifs in the gained enhancers after DHT stimulation identified by motif enrichment analysis. Red, yellow and grey dots represent Top10, significant and not significant motif enrichment, respectively.

To examine this possibility, we performed ChIP-seq for H3K27ac, a histone modification associated with active promoters and enhancers. H3K27ac ChIP-seq was performed in biological duplicates, and correlation and principal component analyses confirmed good reproducibility within each group (Figures S4A, S4B). As expected, H3K27ac enrichment was positively associated with gene expression in both DHT-treated and control cells (Figure 4B), and genes with higher promoter H3K27ac levels generally exhibited greater expression (Figure S4C). We next examined DHT-induced changes in H3K27ac enrichment. Compared with control cells, DHT-treated cells exhibited 3,545 regions with increased H3K27ac and 1,597 regions with decreased H3K27ac (Figure 4C). Regions showing increased H3K27ac were predominantly located in distal intergenic regions (Figure 4D), consistent with the genomic distribution of AR-binding sites. This indicates that the binding of AR to the intergenic DNA regions could activate the corresponding chromatin and enhancers. Indeed, we found enriched AR binding signals in the gained enhancers of DHT-treated cells compare to control cells, but almost no AR binding in the lost enhancers (Figure 4E). Furthermore, the motif analysis of the gained enhancers identified several classical AR interacting transcription factors, such as BATF and AP-1, which may also contribute to the enhancer activation (Figure 4F). Overall, our results demonstrate that the AR could activate the enhancers located in the distal chromatin regions during pig myogenesis.

### Activated AR directly establishes 3D chromatin interactions to promote muscle gene expression

We hypothesized that the enhancers and promoters can form chromatin loops to regulate the transcription of targeted genes which are far upstream or downstream from the AR-bound enhancers. To validate whether AR can serve as the architectural protein to establish long-range chromatin interactions to facilitate communications between enhancers and promoters in pig muscle cells, we performed HiChIP experiments to capture the AR-mediated chromatin interaction loops. More than 20 million de-duplicated valid interactions were identified and the ratio of cis/trans interaction reached 2.6 in both replicates (Figure S5A, S5B, Table S1), indicating a good quality of the HiChIP libraries. The correlation analysis showed high Pearson correlation coefficient (PCC) between the biological replicates at various resolutions (Figure S5C) and then we combined the replicates to call loops. A total of 2,707 AR-mediated chromatin loops were identified as significant interactions at 10kb resolution. We found that the vast majority of these loops were involved in more than 10 contact counts (Figure S5D) and the majority of anchors were involved in the formation of a single loop (Figure S5E). Next, we examined the reliability of the chromatin interaction data and the Aggregated Peak Analysis (APA) showed strong loop strength (Figure 5A)^24^. Notably, when overlap the chromatin loops with the AR ChIP-seq peaks we found that all the loops have AR binding sites on their anchors (Figure S5F) and the AR binding signal was dramatically enriched at the loop anchors compare to the flank regions (Figure 5B), indicating reliability of these loops. Furthermore, the average size of chromatin loops reached 155kb (Figure S5G) and the majority of the loop anchors skip the nearest genes to target the distal genes (Figure S5H), indicating AR established long-range chromatin interactions to connect genes and their distant regulatory elements. Overall, we successfully captured the chromatin interactions directly established by the androgen activated AR.

**Figure 5.**
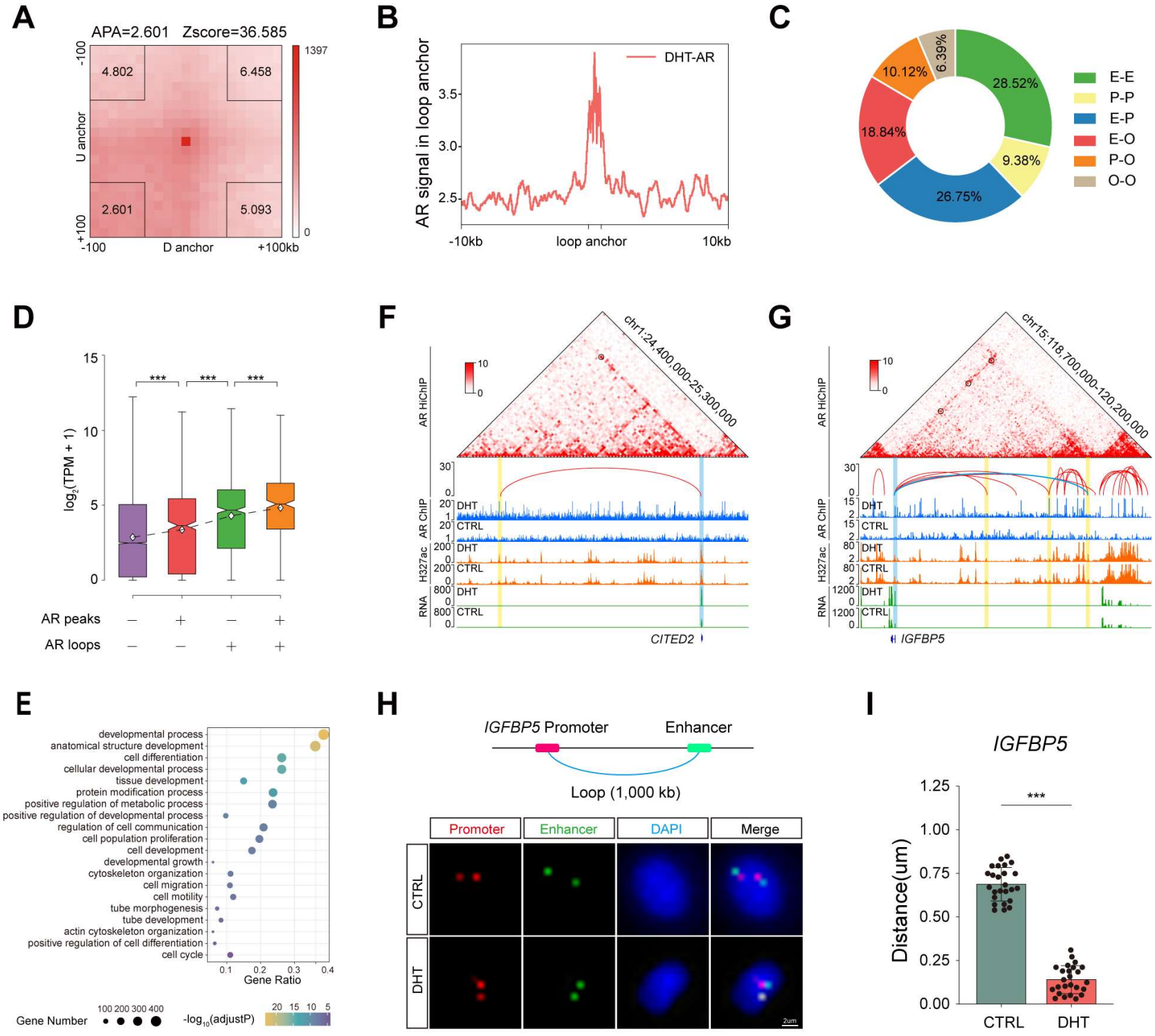
Activated AR directly established 3D chromatin interactions to promote muscle gene expression. (A) Aggregated peak analysis of all chromatin loops identified from HiChIP data. Bin size, 10kbp. (B) AR ChIP peak signal enrichment in the AR-mediated loop anchors. (C) Donut plot showing the percentage of loop interaction types. E, Enhancer; P, Promoter; O, Other. (D) Box plot showing the expression levels of four groups of genes include: (1) genes without AR binding peaks at promoters and not targeted by AR-loops, (2) genes with AR binding at promoters but not targeted by AR-loops, (3) genes without AR binding peaks at promoters but targeted by AR-loops, (4) genes with AR binding at promoters and targeted by AR-loops. (E) Biological process enrichment of genes that are targeted by AR-mediated loops. (F) Representative tracks showing the CITED2 locus. The HiChIP contact map, AR-loops and the AR peaks, H3K27ac peaks, RNA expression with and without DHT treatment were shown. Blue area represents promoter region and yellow area represents enhancers. (G) Representative tracks showing the IGFBP5 locus. The HiChIP contact map, AR-loops and the AR peaks, H3K27ac peaks, RNA expression with and without DHT treatment were shown. Blue area represents promoter region and yellow area represents enhancers. (H) Representative DNA-FISH images showing the IGFBP5 promoter and distal enhancer in primary skeletal muscle stem cells cultured under control or DHT-treated conditions. The promoter and enhancer probes are shown in red and green, respectively, and nuclei were counterstained with DAPI. Scale bar, 2 μm. (I) Quantification of the center-to-center distance between the IGFBP5 promoter and enhancer FISH signals in control and DHT-treated cells. Data are presented as mean ± SEM. Statistical significance was determined by unpaired two-tailed Student’s t-test. ****p < 0.0001.

To further investigate the functional relevance of the AR-mediated chromatin contacts, we categorized the chromatin loops into six types: promoter-promoter (P-P), promoter-enhancer (P-E), enhancer-enhancer (E-E), enhancer-other (E-O), promoter-other (P-O), and other-other (O-O). The majority of AR-mediated loops involved the enhancers such as E-E, P-E and E-O interactions, accounting for over 74% (Figure 5C). This indicates that AR-bound enhancers are activated and form 3D contacts with other chromatin regions. To further explore and compare the 2D and 3D genomic regulatory roles of AR on target gene transcription, all expressed genes identified by RNA-seq were classified into four categories based on the following criteria: whether the gene has an AR binding peak within its promoter (peak to TSS ≤ 3kb) and whether the gene is targeted by AR-mediated loop (loop anchor to TSS ≤ 2.5kb). As anticipated, the direct AR binding to the gene promoters could increase gene transcription (AR peak vs. none). Intriguingly, compare to the AR-bound promoter, AR-mediated chromatin loops had an even more pronounced induction effect on gene expression, as shown by the significantly higher expression levels of AR-loop genes compare to the AR-peak genes. The greatest induction of gene expression occurred when AR binds to gene promoters and simultaneously establishes the 3D chromatin interactions between the promoters and enhancers (Figure 5D). These data demonstrate that 3D chromatin interactions established by the activated AR are critical for gene expression. This is consistent with the observations in prostate cancer cells, where AR can up-regulate transcription through long-range chromatin interaction^25^. These data together underscore the importance of identifying AR target genes based on the long-range chromatin interactions instead of just proximity to the nearest genes. Additionally, we analyzed the genes targeted by the AR-mediated chromatin loops in muscle and the gene function enrichment analysis revealed that these genes are broadly enriched for terms associated with cell development, cell differentiation, cell migration and so on (Figure 5E). Hence, the AR-mediated long-range chromatin interactions promoted the myogenic gene expression.

We further examined the specific genes targeted by AR-mediated chromatin loops. For instance, the IGFBP5 (insulin-like growth factor binding protein 5) is a key player in IGF pathway and regulates many process in cell growth and differentiation^26^. We found several AR-bound distant enhancers could interact with IGFBP5 locus through AR-loops (Figure 5F). Consequently, the gene expression was increased by AR-mediated chromatin interactions following DHT stimulation. Another illustrative example is CITED2 gene (Cbp/p300-interacting transactivator, with Glu/Asp-rich carboxy-terminal domain, 2), which plays a vital role in mitigating muscle atrophy^27^. In this case, AR occupied both the CITED2 promoter and a distal enhancer, which were connected by an AR-associated chromatin loop, while CITED2 expression increased after DHT treatment (Figure 5G). We further assessed the DHT-induced chromatin contacts at the *IGFBP5* and *BCL6* loci using fluorescence in situ hybridization (FISH). The distances between the corresponding anchor probes were shorter in DHT-treated cells than in control cells (Figures 5H, 5I, S5J, and S5K), supporting increased spatial proximity between the loop anchors. These imaging results were consistent with the HiChIP data and provided independent evidence for DHT-induced chromatin contacts at both loci. Together, these findings support a role for AR-associated long-range chromatin interactions in regulating myogenic gene expression in porcine myoblasts.

### AR-mediated chromatin interactions are required for target gene transcription and myogenesis

To further validate the functional relevance of AR-mediated chromatin loops in the precise regulation of myogenic gene expression, we focused on the most upregulated loop target genes and conducted loss-of-function experiments to disrupt the loops by mutating AR binding sites on the corresponding loop anchors. Cyclin D1 (CCND1), a member of the cell cycle protein family, plays a critical role in cell proliferation and differentiation in muscle cells^28^, was chosen for further investigations. We found that AR establishes chromatin loops to tether the distal enhancers to the proximal promoter of CCND1, thereby promoting its transcription (Figure 6A). The HiChIP chromatin loop analysis revealed chromatin interactions between the three enhancers (Enh.1, Enh.2, Enh.3) and the promoter, as well as between Enh.2 and Enh.3. We utilized CRISPR/Cas9 to delete the AR binding sites in each enhancer and then examined the chromatin interaction frequency of the corresponding enhancer/promoter loops (Figure S6A-D). Three lines of KO cells (KO#1, KO#2, KO#3) were successfully created and each cell line contains the corresponding mutated loop anchor which lacks the AR binding sites in Enh.1, Enh2 and Enh.3 respectively (Figure S6E). The chromosome conformation capture (3C)-PCR showed that the contact frequency between enhancer and promoter were significantly reduced in the KO cells where the enhancer anchor was mutated. For instance, in KO#1 cells, the interaction loop strength of promoter/enhancer 1 was significantly decreased, whereas the contact frequency of promoter/enhancer 2 and promoter/enhancer 3 were unaffected (Figure 6B-C). This indicates that multiple enhancers could connect to the same promoter via different chromatin loops directed by AR and these chromatin loops were acting independently and do not interfere with each other. Moreover, the RT-qPCR analysis showed that the expression of CCND1 was significantly reduced in all three types of KO cells (Figure 6D), suggesting that the chromatin interactions are necessary for the proper transcription of loop-targeted genes.

**Figure 6.**
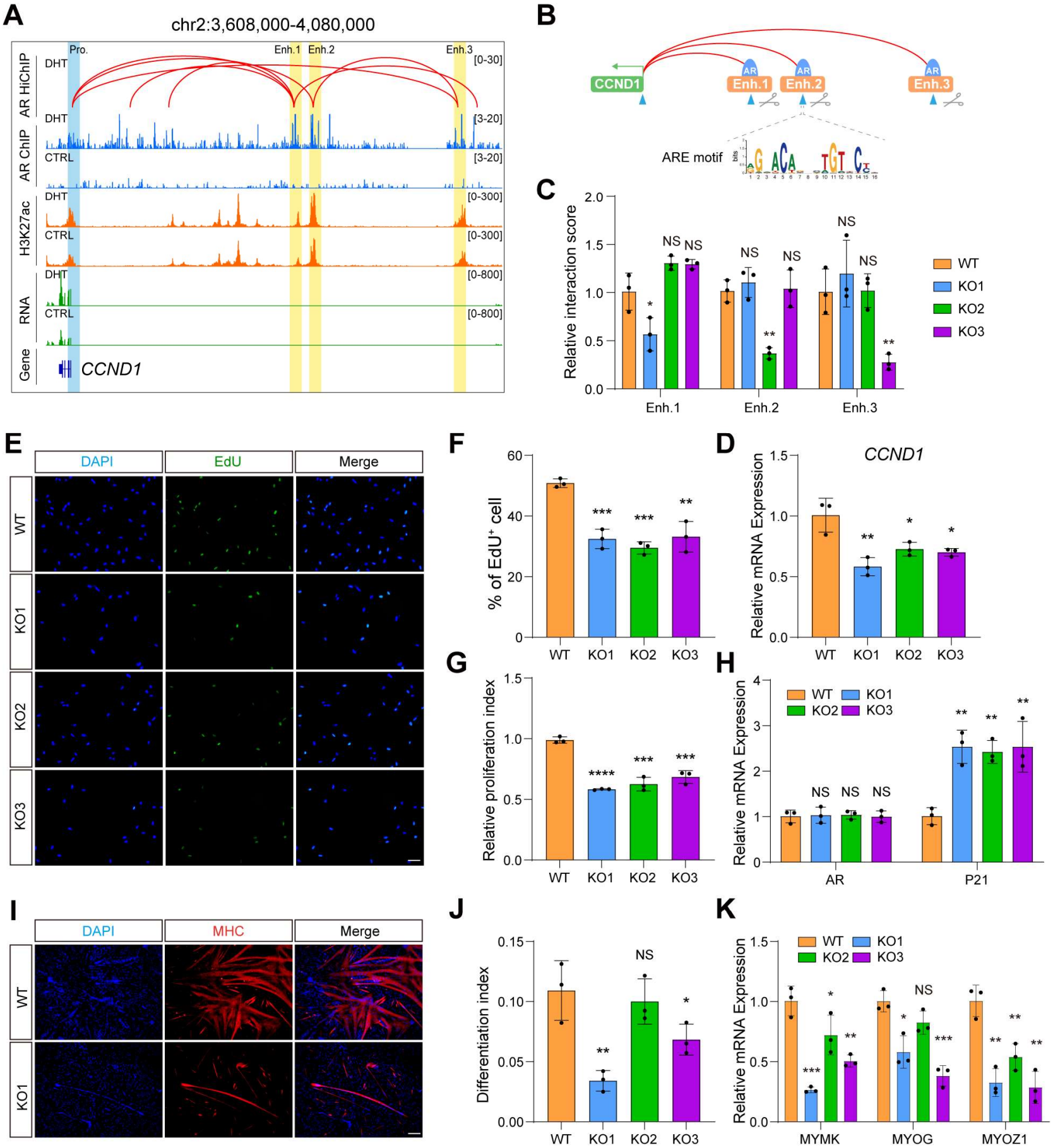
AR-mediated chromatin interactions are required for CCND1 transcription and myogenesis. (A) Genome tracks showing the genomic region around CCND1. Blue highlighted areas represent promoters and yellow highlighted areas represent enhancers. (B) The strategy for the CRISPR-Cas9-mediated deletion of AR-binding motifs to produce three different KO cells. The primers for 3C-qPCR are marked with triangles. (C) 3C-qPCR validated the reduction of contact frequency of loop “Enhancer1-Promoter” in KO1 cells compared to the wild type, KO2 and KO3 cells. The similar reduction of loop frequency was observed in KO2 and KO3 cells. (D) The mRNA expression of CCND1 in KO1, KO2 and KO3 cells. (E) EdU staining in KO1, KO2 and KO3 cells. (F) Quantification of EdU+ muscle stem cells in (E). n=3 replicates for each group. (G) Relative proliferation rate measured by CCK8. n=3 replicates for each group. (H) The mRNA expression of AR and P21 in different types of cells. (I) Immunofluorescence staining for MHC 4 days after myogenesis in wild type and KO1 cells. Differentiation index calculated by MHC cells/ total cells. (J) Differentiation index of (H) was calculated by MHC+ cells/ total cells. n=3 replicates for each group. (K) The mRNA expression of MYMK, MYOG and MYOZ1 in different cells during differentiation. n=3 replicate for each group; data are mean ± s.d.; *p<0.05, **p<0.01, ***p<0.001, ****p<0.0001; NS, not significant by unpaired two-tailed t-test.

We further examined the cell proliferation and differentiation in the KO cells to determine if the myogenic capacity was compromised by the disruption of AR-loop. The EdU assay revealed that all three lines of KO cells have reduced proliferation rates compared to the wild-type cells and the CCK8 analysis confirmed a decrease in live cell numbers (Figure 6E-G). Meanwhile, the expression of the cell cycle inhibitor P21 was significantly increased in the KO cells (Figure 6H). Next, we cultured an equal number of wild-type and KO cells to evaluate the myogenic differentiation capacity. After 2 days of proliferation followed by 3 days of differentiation, the KO cells displayed impaired myogenic differentiation as indicated by the reduced myogenic fusion index and decreased expression of myogenic genes (Figure 6I-K). Hence, the disruption of AR-mediated chromatin loops impaired the myogenic proliferation and differentiation, mimicking the muscle developmental defects observed in castrated pigs.

### An engineered porcine AR variant retains chromatin binding activity and promotes myogenesis without androgen

The data above suggest that only the androgen-induced AR, but not the AR without ligand activation, can bind to chromatin and establish enhancer-promoter loops to direct the myogenic gene expression program in pig muscle cells. Therefore, in the castrated pigs where androgen is nearly absent, AR cannot be activated to instruct proper gene expression in muscle cells, ultimately leading to the retardation of muscle growth. We were interested to search for alternative means to reactivate AR in the absence of androgen in the castrated pigs to support the muscle development. In human advanced prostate cancer, the constitutively active AR variants lacking the ligand-binding domain including the isoform AR-V7 frequently contribute to the castration-resistant prostate cancer after androgen deprivation therapy^29,30^. Inspired by the domain structure of human AR-V7, we engineered a ligand-binding-domain-deficient porcine AR construct, designated pAR-V, and examined whether it could regulate chromatin independently of androgen.

The pig myoblasts were cultured in hormone-deprived CDSS medium to adapt the cells with androgen-free conditions. Subsequently, we transfected the cells with same amount of full-length AR and pAR-V, and simultaneously treated the cells with or without androgen while inducing differentiation. As expected, the ChIP-qPCR analysis revealed that the AR could bind to the promoters of the muscle genes only in the presence of androgen. Without androgen, the AR could not bind to the targeted chromatin regulatory regions. Surprisingly, we found that pAR-V could bind to the same chromatin regions even in the absence of androgen (Figure 7A). Consequently, the transcription of AR target genes was induced upon pAR-V overexpression compared to the AR in the absence of androgen (Figure 7B). This indicates that pAR-

**Figure 7.**
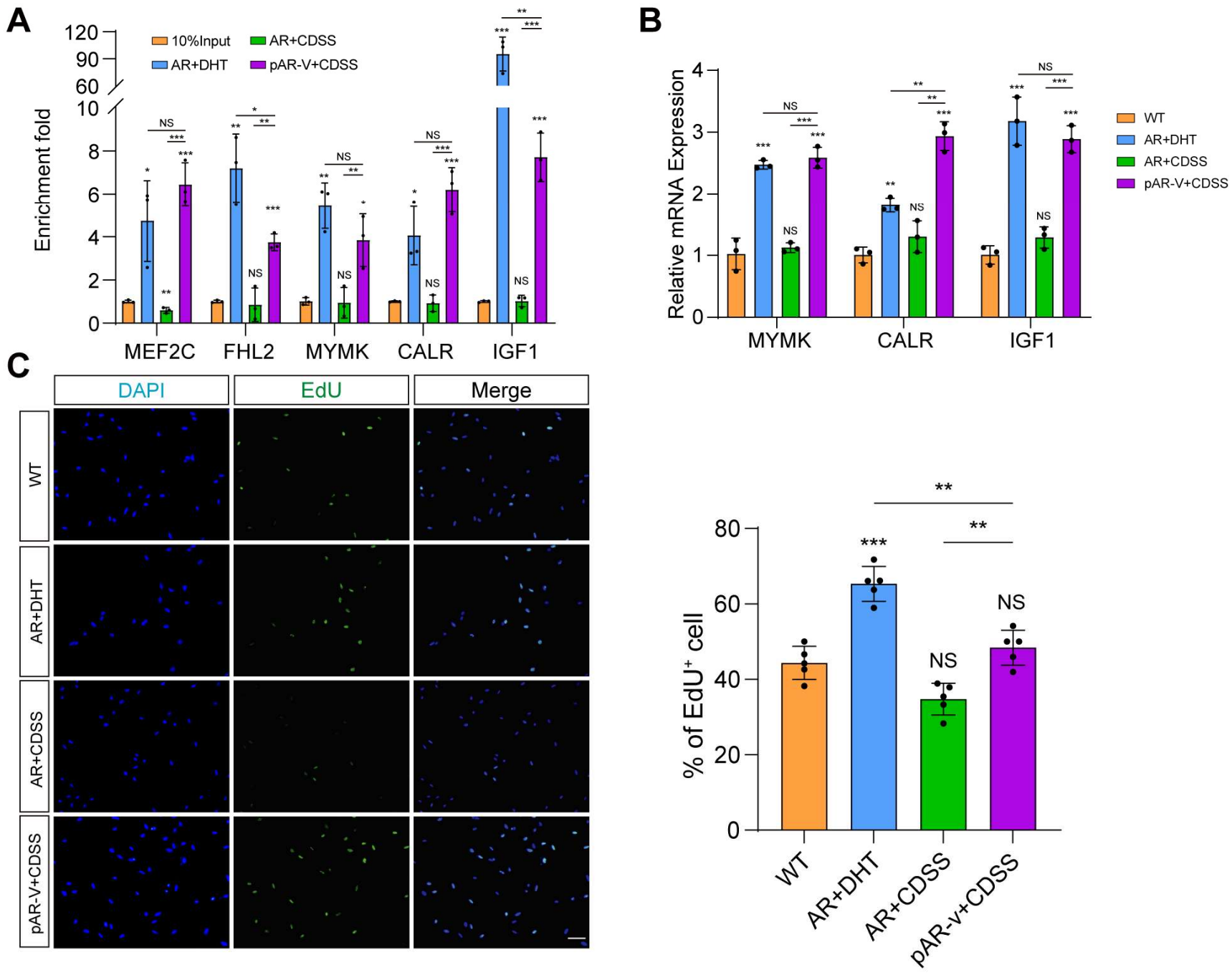
A variant of pig AR (pAR-V) binds to chromatin and promotes myogenesis without androgen. (A) ChIP-qPCR validates the binding of pAR-V to the androgen responsive elements (ARE) without androgen. The promoter regions of MEF2C, FHL2, MYMK, CALR and IGF could be targeted by the androgen-activated AR but not the inactivated AR. pAR-V can bind to these sequences even in the absence of androgen. (B) The mRNA expression levels of MYMK, CALR, IGF1 were induced by pAR-V without androgen. (C) EdU staining and quantification of EdU+ cells. n=4 replicate for each group; data are mean ± s.d.; *p<0.05, **p<0.01, ***p<0.001; NS, not significant by unpaired two-tailed t-test.

V maintains chromatin binding and transcriptional activation independently of androgen. Furthermore, muscle cell proliferation was notably increased in cells transfected with pAR-V compared to those expressing full-length AR under androgen-free conditions, achieving comparable levels with the AR-expressing cells in the presence of androgen (Figure 7C). In addition, under androgen-free conditions, the myogenic differentiation capacity was significantly enhanced in the pAR-V expressing cells compared to the control cells transfected with control pcDNA3.1 plasmid (Figure S7). Therefore, without androgen, the pig AR variant pAR-V can still bind to the chromatin to promote muscle cell proliferation and myogenesis, thus provide us a promising target for enhancing the muscle growth in the castrated pigs.

## Discussion

Steroid hormones are a class of steroids that control a wide range of physiological functions including metabolism, inflammation, immune responses and the development of sexual characteristics. These hormones exert powerful effects on nearly every tissue in the body. These myriad effects of steroid hormone are mediated by intracellular steroid receptor proteins, which respond to the hormonal signals and then bind to DNA in the nucleus to regulate the transcription of target genes^31^. These inducible transcription factors are particularly notable for their dynamic binding to chromatin in a hormone-dependent manner^32^. A major distinct feature of steroid hormone receptors is their ability to efficiently transmit external growth signals to the transcriptional activation or repression of specific genes within the cell nuclei^33^. This highly selective transcriptional regulation underscores the importance of steroid receptor in regulating chromatin architecture during normal and malignant tissue development is increasingly being recognized. For instance, the androgen-androgen receptor (AR) signaling play an essential role in the male reproductive organs as well as the development of secondary sexual characteristics such as the superior muscle mass and strength in males over the females^1^. Therefore, in this study, we focused on the higher-order chromatin organization features centered on AR in the muscle tissue, a major androgen target tissue outside of the reproductive system. To our knowledge, this is the first study showing ligand-dependent nuclear receptors acquire chromatin architectural activity to directly establish long-range chromatin interactions for efficient expression of target genes.

The comparative transcriptome analysis in the muscle revealed that androgen-AR stimulate the expression of gene associated with myogenic proliferation and differentiation. In order to understand the genomic actions of AR in muscle cells, we performed ChIP-seq to identify the chromatin binding patterns of AR. The nuclear receptors regulate transcription by binding to response elements that can be located either near or far from their target gene^34^. Similar to prostate cancer cells, we found that the AR-bound sites were mostly enriched at distal regulatory elements in muscle. Furthermore, these distal AR-bound regions were also marked by the active chromatin histone H3K27ac and defined as gained enhancers upon androgen treatment. It indicates that the ligand-induced AR can bind and activate the distal enhancers and prompts us to discover the target genes of these distal regulatory elements. To achieve this, we utilized the HiChIP to capture the genome-wide AR-mediated chromatin interactions. Indeed, our findings indicated that androgen treatment induces the formation of AR-mediated chromatin interactions in a hormone-dependent manner. In other words, the ligand-activated AR functions as an architectural protein to directly establish 3D chromatin loops that connect the cis-regulatory elements with their target genes to instruct cellular processes in muscle. Herein, we provide the first evidence that that AR-mediated chromosomal topological connectivity plays a role in skeletal muscle function.

Using HiChIP against AR, we observed that AR-mediated chromatin loops drive more robust gene up-regulation compared to AR-bound promoters. The significance of these AR-loops in muscle gene expression and cellular myogenesis was further validated with loss-of-function experiments. For instance, CRISPR-Cas9 disruption of the AR binding sites at the distal loop anchors abolished the chromatin interactions and blocked the CCND1 expression and cell proliferation. These results demonstrate changes in the DNA sequence can locally alter the dynamics of both AR-DNA binding and AR-mediated loops, consequently impact transcriptional output and cellular processes. Future works that assaying the sequence variations in the distal AR-bound regions would help to explain the difference in coding gene expression and skeletal muscle physiology driven by androgen.

Although AR is expressed in many organs and even in the castrated animals without androgen, the genomic actions of AR are thought to be distinct between different tissues. From this study and the previous report^25^, we also discovered that the connectivity of the AR-mediated gene networks in muscle and prostate are very different, since there are very few shared target genes between the two tissue-specific networks driven by AR (Figure S8). Therefore, the identified distal AR-bound enhancers and the associated chromatin interactions might serve as potential targets of genetic manipulations for enhancing muscle development and function. This approach could help alleviate the muscular atrophy caused by androgen deprivation therapy in the prostate cancer patients.

Since the AR does not bind to chromatin in muscle tissue without androgen, we explored alternative means to support the muscle development and function in the castrated animals. In many cases of the castration-resistant prostate cancer, the failure of androgen deprivation therapy is not accompanied by the loss of the AR expression or AR activity, but rather with restoration of AR activity through a variety of compensatory mechanisms, including AR mutations or splice variants mostly in the ligand-binding domain that conferring ligand independency. For example, the human AR-splicing isoforms, such as AR-V7, encoding the truncated AR protein which lacks the ligand-binding domain, results in constitutive activation of the AR, thereby promoting variant-carrying tumor cells to bypass the need for androgen^29,30,35^. By overexpressing the pig equivalent AR-V7 in the muscle cells, we demonstrated the clinical potential and agricultural benefits of this strategy in enhancing muscle function in the absence of androgen. Notably, the present study does not establish that pAR-V is endogenously expressed in porcine tissues either before or after castration. These proof-of-concept experiments show that removal of the ligand-binding domain permits ectopically expressed porcine AR to retain transcriptional activity in androgen-depleted cultured myoblasts. Whether a comparable AR variant occurs naturally or has physiological relevance in pigs remains unknown.

In summary, current work has significantly advanced the understanding of sex hormone-regulated gene transcription in non-reproductive organs that responsible for secondary sex characteristics. We present the first evidence that active AR directly establish 3D chromatin interactions to promote target gene transcription in skeletal muscle. These AR-mediated chromatin loops are essential for the proper myogenesis and may also contribute to the increased muscle strength observed in males. In addition, our findings offer new targets and strategies for developing approaches to combat muscle atrophy caused by androgen deprivation.

## Methods and materials

### Animals

Male newborn piglets from the same litter were divided into two groups and were free-fed until 3 months old. After stabilization and anesthesia, castration and sham operations were performed. All pigs continued be free-fed until 6 months old and then sacrificed. The body weight, backfat thickness and longissimus dorsi muscle area were measured from surgery to sacrifice. Muscle samples for immunofluorescence staining and RT-qPCR were taken from longissimus dorsi muscle and biceps femoris muscle, rinsed with PBS, immediately frozen in liquid nitrogen and transferred to −80°C. All experimental protocols for animals used in this study were performed in accordance with the guidelines of the Animal Care and Ethics Committee of Huazhong Agricultural University (HZAUMO-2021-0188).

### Cell culture and transfection

Pig muscle stem cells (pMSC) were obtained from Yorkshire newborn piglets as previously described^36^ and maintained in RPMI-1640 medium supplemented with 20% fetal calf serum and 125ng/ml chicken embryo extract. All cells were cultured at 37°C under 5% CO2 atmosphere. To establish the non-hormone conditions, the Charcoal: Dextran Stripped Fetal Bovine Serum (CDSS) was used instead of fetal bovine serum for more than 2 days prior to the experiment. To induce myogenesis, cells were cultured in DMEM supplemented with 1% horse serum or CDSS for 2-4 days. For cell proliferation assay, cells were planted with 3000 per well in 96-well plates and cultured with different conditions for 2 day. After that, cell counting kit-8 (Vazyme, #A311-01) was used to measure cell proliferation by incubating at 37 °C for 1 h. The optical density (OD) value was measured at 450 nm using a Microplate Reader (PerkinElmer, Enspire). For ChIP and HiChiP experiments, cells were harvested and fixed by 1% formaldehyde for 10 min at room temperature and quenched by adding 200 mM glycine for 10 min. The cells were spun down and washed twice using PBS supplemented with proteinase inhibitor tablets and cell pellets were kept at −80°C for further use.

The Tet-ON lentivirus vector pCW-AR used in this study containing a 3×Flag-tagged full-length mouse and pig AR cDNA derived by the Tetracycline Responsive Element (TRE) promoter. Lentivirus supernatant was generated with HEK293T cell transfected with three plasmids containing pCW-AR and two helper plasmids psPAX2 and pMD2.G. The primary myoblasts were transduced with lentivirus for 2 days and selected in 2 μg/mL puromycin for 7 days until 100% cell death was observed in control cells. Cells were expanded in standard growth medium and seeded in appropriate plates and grown to confluence. AR expression was induced by supplementing the medium with 2 μg/mL doxycycline. Cells were given fresh media supplemented with doxycycline every day. The CTRL cells are pMSC supplemented with 20% CDSS and stably integrated with Tet-on AR cassette with adding doxycycline for 5 days. The DHT cells are the CTRL cell supplemented with 100 nM DHT.

### Immunofluorescence staining

Cells in each well were fixed for 5 min in 4% for polyformaldehyde (Biosharp, #BL539A), and were washed twice with PBS (Biosharp, #BL302A) at room temperature (25°C). Cell membrane was permeabilized using 0.5% Triton X-100 in PBS for 10 min and then blocking with 10% goat serum in 0.5% Triton X-100 for 1 h at room temperature. The primary antibody was added at 1:500 dilution, and was incubated with 10% goat serum in 0.5% Triton X-100 at 4°C overnight. This was followed by incubation with the Alexa Fluor-labelled secondary antibody at 1:500 dilution at room temperature for 2 h. Nuclear staining was carried out with 50 ng/mL DAPI for 10 min at temperature. Fluorescent images were collected using the fluorescence microscope. Differentiation index were calculated as MHC^+^DAPI^+^/DAPI^+^ from three or more images.

### mRNA extraction, real-time quantitative PCR

Cells and samples were lysed in Trizol (Vazyme, #R401-01) and RNA was extracted following manufacture’s recommendations. RNA concentration was measured on NanoDrop2000 (Thermo Scientific, USA). 1 μg of RNA was reverse transcribed using PrimeScript^TM^ RT reagent Kit (TaKaRa, #RR037A). Real-time quantitative PCR (RT-qPCR) was performed using SYBR Green Mix (ABclonal, #RK21203) following manufacturer’s instructions. Expression was normalized to GAPDH using 2^-△ △ Ct^ method. For comparisons of the expression, we used a two-tail t-test. The error bras indicate the SD. RNA-Seq was performed on duplicates for each sample and the number of sequences obtained in each replicate is shown in Table S2.

### ChIP-seq

Before lysing cell pellets, 100 mL protein G Dynabeads (Thermo Scientific, #10004D) were coated with 7–10 mg primary antibody in a 1.5 mL LoBind tube (Eppendorf, #0030108051) and were rotated on tube revolver (Thermo Scientific, #88881002) at 4 C overnight. The cell pellets were thawed on ice and resuspended in 0.1% SDS lysis buffer (50 mM HEPES, pH 7.5; 150 mM NaCl; 1 mM EDTA; 1% Triton X-100; 0.1% buffer and rotating at 37 C for 5min. The nuclei were resuspended in 0.1% SDS lysis buffer and were subjected to sonication (Sonics VCX130) by setting pulsing on 20 s, off 30 s, amp 34% and duration for 6 min. The clear supernatant chromatin was collected by centrifuging 13000 rpm at 4°C for 15 min. Chromatin was pre-cleared by incubating with uncoated protein G beads at 4°C for 1 h. Then incubate the chromatin with antibody-coated protein G beads with rotation at 4°C overnight. Reversing beads crosslink was performed by adding 200 mL elution buffer (1% SDS in 10 mM Tris-HCl pH 8.0) into the tube and shaking 900 rpm in ThermoMixer (Eppendorf, #5382000074) at 65 ° C for 30 min. The ChIP DNA was obtained by proteinase K (Invitrogen, #AM2546) digestion at 55°C overnight and Phenol: Chloroform: Isoamyl Alcohol (25:24:1) (Coolaber, #SL2040) extraction. The DNA concentration was measured by Qubit 4.0 (Invitrogen, #Q33238) and 250 ng DNA was sheared into about 200 bp fragments by High Performance Sample Preparation System (Covaris, #S220) for further use. The ChIP-Seq libraries were prepared following the instructions of NEBNext Ultra II DNA Library Prep Kit for Illumina (NEB, #E7645) and the size selection was performed with PippinHT System (Sage Science, USA). The sequencing was performed on Illumina platform by 150 bp paired-end mode. ChIP-Seq was performed on duplicates for each sample and the number of sequences obtained in each replicate is shown in Table S3.

### BL-HiChIP

The BL-HiChIP was modified from a previously HiChIP protocol and in situ ChIA-PET^37,38^. Briefly, 10^7^-10^8^ formaldehyde crosslinked cells were suspended with Hi-C lysis Buffer(10 mM Tris-HCl, pH 7.5; 10 mM NaCl; 0.2% NP40; proteinase inhibitors) for 20 min at 4°C and permeabilized using 0.5% SDS at 62°C for 10 min, which was followed by addition 10% Triton X-100, incubation of 10min at 4°C to quench SDS, followed by addition of AluI (NEB, #R0137L) and incubation at 37°C overnight for in situ digestion. After digesting, pellets were suspended in A tailing solution composed of NEB buffer 2, 100 mM dATP (NEB, #N0440S), Klenow (3’ →5’ exo-) (NEB, #M0212L) and incubated at room temperature for 90 min. The in-situ proximity ligation with biotinylated bridge linker (Li et al., 2017b) was performed by adding NEB T4 DNA ligase buffer (NEB, #B6058S), BSA (TAKARA, #2320), Bridge linker (200 ng/mL), T4 DNA ligase (NEB, #M0202L) and incubating at 16°C overnight. After ligation, the nuclei with in situ proximity ligation were treated with λ-exonuclease (NEB, #M0262S) and exonuclease I (NEB, #M0293V) for 1h at 37°C to remove noise DNA contain no ligation DNA or Bridge linker, which was then subjected to sonication and chromatin immunoprecipitation with antibody (Table 4). The ChIP DNA was obtained by proteinase K digestion at 55°C overnight and Phenol: Chloroform: Isoamyl Alcohol (25:24:1) extraction, then following Tn5 tagmentation (Vazyme, #TD501-01), and biotin selection; paired-end tags were amplified by PCR. Size selection was subjected to 300 bp to 800 bp by PippinHT System and the sequencing was performed on Illumina platform by 150 bp paired-end mode. BL-HiChIP was performed on duplicates for each sample and the number of sequences obtained in each replicate is shown in Table S1.

## 3C-qPCR

Cells (1–5×10^6^) were lysed in Hi-C lysis Buffer and rotate for 20 min followed by centrifugation at 2,500 g for 5min at 4°C. The pellets were resuspended in 0.5% SDS for 10 min at 62°C and quenched SDS by adding 10% Triton X-100 HindIII (NEB, #R0104M) were then added and incubated overnight at 37 ° C. Following enzyme inactivation, the DNA was ligated overnight at 16°C by adding T4 DNA ligase. The samples were treated with proteinase K and reverse crosslinked overnight at 55°C. 3C-DNA was extracted by phenol/ chloroform and dissolved in 100 mL of 10 mM Tris-HCl, pH 8.0 and the concentration was measured by Qubit. The triplicates per sample (100 ng of each replicate) were detected for qPCR amplification and the interaction score were analyzed by 2^-△△Ct^ method. The error bars indicate the SD. 3C-qPCR primer sequences can be found in Table S5.

### Construction of knockout cells using CRISPR/Cas9

PSC-Cas9 cell was constructed by using the Ef1a-SpCas9 adenovirus vector. Several gRNAs were designed for deleting ARE motif located in the enhancers (https://zlab.bio/guide-design-resources) and the most efficient pair was selected. Primers containing sgRNA sequences were used to amplify U6 sequence using pUC57-U6 plasmid (Addgene, #115520) as template and the PCR products were cloned into the pGL3-U6-sgRNA-EGFP and pGL3-U6-sgRNA-mCherry vector using the BsaI (NEB, #R3733L) restriction enzyme. The plasmid was named pGL3-KO plasmid. PSC-Cas9 cells (10^5^) were transfected by JetPrime with 2 μg pGL3-KO plasmid and 2μg Ef1a-TagBFP plasmid. The negative control was set as PSC-Cas9 cells. GFP-positive and mCherry-positive cells were sorted by FACS into 12-well plates 72h post transfection. Genotyping of the cells was performed when the number of cells is sufficient. Cells with mutations at both chromosomes were expanded and used for RT-qPCR and 3C-qPCR experiments. The gRNA and all primers sequences are described in Table S5.

### DNA fluorescence in situ hybridization

DNA fluorescence in situ hybridization (DNA-FISH) was performed to visualize the spatial proximity between selected promoter and enhancer regions in primary skeletal muscle stem cells. Specific targeting probes against the indicated promoter and enhancer regions were designed and synthesized by Spatial FISH Ltd. Primary pig myoblasts were seeded onto chamber slides and divided into control and DHT-treated groups before fixation. Cells were fixed with 4% paraformaldehyde, and a reaction chamber was assembled on each sample for subsequent reactions. After fixation, samples were dehydrated with 100% methanol, denatured at 92 °C for 10 min, and hybridized with targeting probes in hybridization buffer overnight at 37 °C. Samples were then washed three times with PBST, followed by probe ligation in ligation mix at 22 °C for 2 h. After three additional washes with PBST, rolling circle amplification was performed using Phi29 DNA polymerase at 30 °C overnight. Fluorescent detection probes diluted in hybridization buffer were subsequently applied to the samples. After final washes, samples were mounted with mounting medium and imaged using a Leica THUNDER Imaging System. The center-to-center distance between promoter and enhancer FISH signals in individual nuclei was measured using Leica imaging software. Only intact nuclei containing unambiguously identifiable promoter and enhancer FISH signals were included in the distance analysis.

### RNA-seq Data Analysis

After checking raw data quality by fastqc(https://www.bioinformatics.babraham.ac.uk/projects/fastqc/), trimmomatic^39^ was used to trim reads and filter low quality reads. The clean reads were then mapped to pig reference genome (Ensembl, Sscrofa11.1) using hisat2^40^. Samtools^41^ was used to generate bam file filtered reads with MAPQ < 30. Read counts for each sample were quantified by featureCounts^42^. Differentially expressed genes was identified by DESeq2^43^ with q < 0.05 and absolute fold change ≥ 2 thresholds. The raw read counts matrix was normalized using Transcript Per Million (TPM) methods for DEGs heatmap plotted by ‘ComplexHeatmap’^44^. Gene set enrichment analysis (GSEA) and Gene set variation analysis (GSVA) were conducted by ‘clusterProfiler’^45^. For GSVA, all human muscle-related processes were downloaded from MSigDB (https://www.gsea-msigdb.org/gsea/msigdb). Pig gene IDs were then transferred into human gene symbols using Ensembl Biomart tool for further GSVA analysis.

### ChIP-seq Data Analysis

Filtered ChIP-seq reads obtained by trimmomatic^39^ were aligned to the pig reference genome (UCSC, susScr11) using Bowtie2^46^. Only uniquely mapped reads were retained. PCR duplication was then removed using picard ‘MarkDuplicates’ (https://broadinstitute.github.io/picard/). After a high correlation between replicates was confirmed, replicates of each group were pooled for further analysis. Deeptools subroutine^47^ was used to generate bw file for pyGenomeTracks visualization^48^. Peak calling was conducted by MACS2^49^. For AR ChIP-seq, we set parameter with ‘-q 0.05’. For H3K27ac ChIP-seq, we set parameter with ‘-q 1e-6’. ChIPseeker^50^ was used to assign peaks to distinct genomic regions. Motif enrichment analysis was performed by HOMER^51^. All profile and heatmap showing ChIP-seq signal intensity with given regions were plotted by Deeptools^47,52^. Differentially modified regions from H3K27ac ChIP-seq data were identified using DiffBind^53^.

### Binding and Expression Target Analysis

To predict activating or repressive function prediction of AR in muscle cells, Binding and Expression Target Analysis (BETA; http://cistrome.dfci.harvard.edu/BETA/)^23^ was used to integrate RNA-seq and ChIP-seq data and infer AR direct target genes. Briefly, the peak file from MCAS2^49,54^ output and the expression file from DESeq2^43^ output were used as BETA input with minor modifications. The refseq gene information file was downloaded from the UCSC Table Browser^55^. The regulatory potential score of each gene was calculated using the “plus” command with the parameter of “--pn 10896 --da 500”. Peaks within 100kb of the TSS of the gene were considered in the calculation of the regulatory potential score.

### BL-HiChIP Data Analysis

For BL-HiChIP data, raw reads were trimmed and filtered using the TrimGalore (https://github.com/FelixKrueger/TrimGalore) after quality checking with fastqc (https://www.bioinformatics.babraham.ac.uk/projects/fastqc/). Clean reads obtained above step was then removed the bridge linker by ChIA-PET2^56^ using ‘trimLinker’ command with the parameter of “-t 12 -m 1 -k 1 −l 16 -A ACGCGATATCTTATC -B AGTCAGATAAGATAT”. After removal of bridge linker, HiC-Pro^57^ was used for further data processing. Firstly, ‘digest_genome.py’ script was used to generate restriction fragments file with parameter of ‘-r AG^CT’. Bowtie2^46^ was then called to map the pair-end reads to pig reference genome (UCSC, susScr11) with the parameter “-s mapping”. The obtained alignment reads were then assigned to restriction fragments and filtered invalid pairs, such as dangling end and self-cycle pairs, using the parameter “-s proc_hic”. The allVaildPairs file was generated with the parameter “-s merge_persample” and then used to build raw contact maps with the parameter “-s build_contact_maps”. Iterative correction and eigenvector decomposition (ICE) normalization algorithm^58^ was used to generated normalized contact matrix with the parameter “-s ice_norm”. Parameter “-s quality_checks” was used to visualize BL-HiChIP data quality. After confirming a high correlation between each replicate, the valid pairs were then merged. Raw and iced contact matrix was generated using pooled allVaildPairs file at 1Mb, 500kb, 100kb, 40kb, 25kb, 10kb resolutions. For further analysis, allVaildPairs file was converted to hic file using ‘hicpro2juicebox.sh’ script and cool file was then converted from hic file using hic2cool (https://github.com/4dn-dcic/hic2cool).

### Loop calling and annotation

FitHiChIP^59^ was used to get significant interaction at 10kb resolution from all valid interaction with parameters ‘IntType=3 UseP2PBackgrnd=0 BiasType=1 MergeInt=1 QVALUE=0.05’. Only significant interaction that distance from 20kb to 2Mb was identified as loop. Aggregated peak analysis was performed by juicer^60^ ‘apa’ command with parameters ‘-k KR -r 10000 -u’ for validation of the loop strength. For loop annotation, Transcription start site (TSS) information of all genes was prepared. The loop anchors identified by loop caller were firstly extended by 2.5kb at both directions using bedtools “slop”^61,62^. TSS position and H3K27ac peaks obtained from MACS2 were then used to annotate loop mediated by AR. Promoter-Promoter (P-P) loop was defined as both anchors of a loop overlapping with TSS. Enhancer-Enhancer (E-E) loop was defined as both anchors of a loop overlapping with H3K27ac peak and no TSS. Enhancer-Promoter (E-P) loop represented one anchor overlapping with TSS and another anchor overlapping with H3K27ac peak but no TSS. Enhancer-Other (E-O), Promoter-Other (P-O) loop represented only one anchor overlapping with H3K27ac peak or TSS, while another anchor was not overlapped by H3K27ac or TSS. Other-Other (O-O) loop represented both anchors of a loop not overlapping with H3K27ac or TSS.

### Functional enrichment analysis

For gene functional enrichment analysis, g:Profiler (https://biit.cs.ut.ee/gprofiler/gost)^63^ was used to obtain significantly enriched term or pathway.

### Quantification statistical analysis

Significantly Statistical differences of quantitative data between groups were evaluated by unpaired two-tail t-test. All quantitative data of histogram are represented as Mean ± SD by at least three independent biological replicates. The significant p values of all boxplots were calculated using Wilcox’s test. For BETA analysis, Kolmogorov-Smirnov test was used to evaluate the significance of the up or down group relative to the static group.

## Data availability

RNA-seq, AR ChIP-seq, H3K27ac ChIP-seq and BL-HiChIP data that support the findings of this study are available in the SRA database under the accession codes PRJNA1134899. https://dataview.ncbi.nlm.nih.gov/object/PRJNA1134899?reviewer=vl0mdf7vbe8m56h26rbllmemf3

## ACKNOWLEDGEMENTS

This work was supported by National Key R&D Program of China (2021YFF1000601).

## AUTHOR CONTRIBUTIONS

B.H., Y.H., R.R., S.W., Z.P., J.Z. performed experiments and compiled data. B.H., D.Z., and H.W. conceived the project, wrote and edited the manuscript.

---

**Figure S1.**
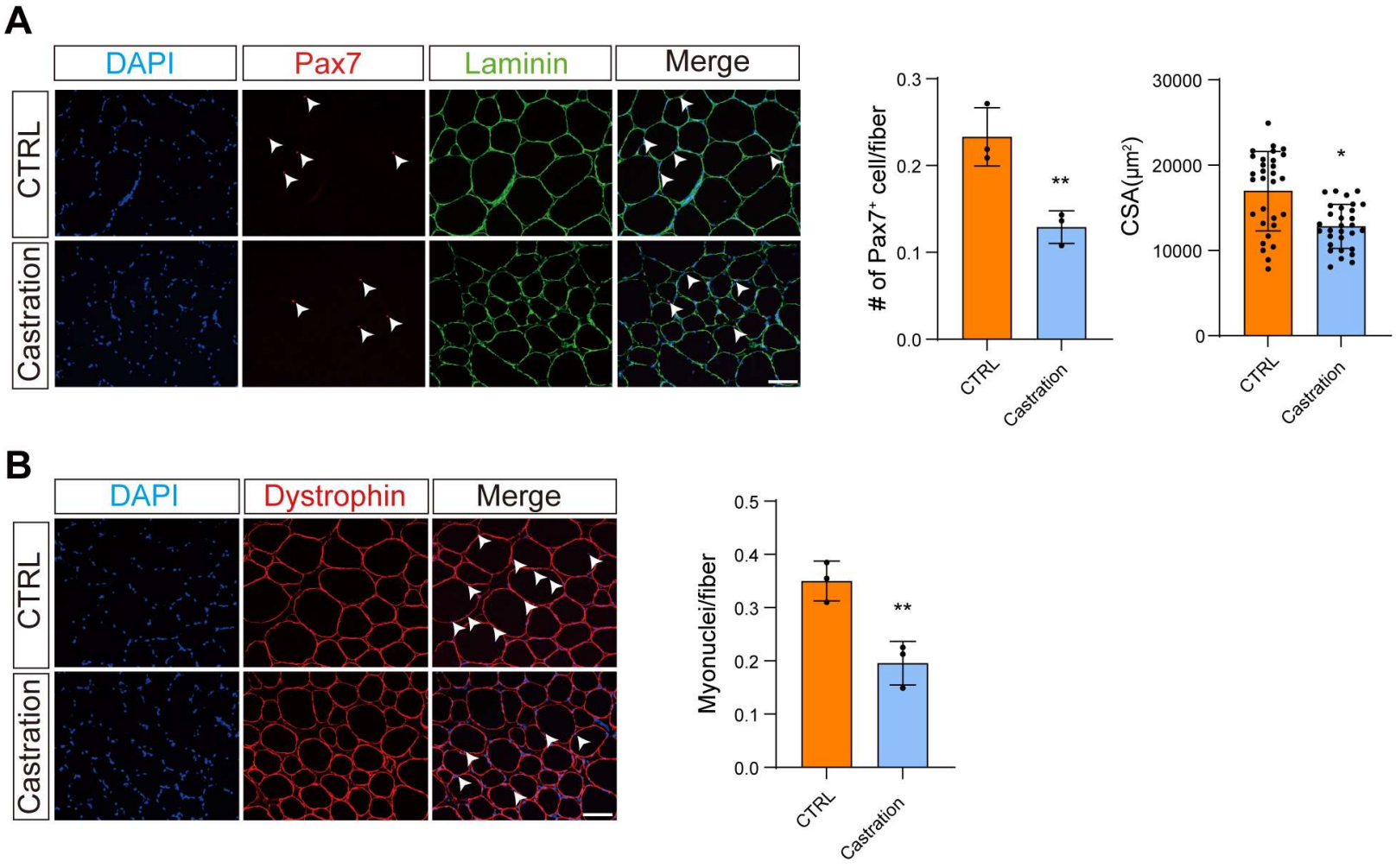
Muscle stem cell number and myofiber size were reduced in biceps femoris muscle of castrated animals. (A) Representative immunofluorescence staining for PAX7 and Laminin in biceps femoris muscle. Arrowhead indicate the muscle stem cell(left); scale bars, 100μm. Quantification of muscle stem cell and cross-sectional area in immunofluorescence staining image(right). (B) Immunofluorescence staining for Dystrophin in biceps femoris muscle. Arrowhead indicate the myonuclei(left); scale bars, 100μm. Quantification of myonuclei in immunofluorescence staining image(right). n=4 replicates for each group; data are mean ± s.d.; *p<0.05; **p<0.01 by unpaired two-tailed t-test.

**Figure S2.**
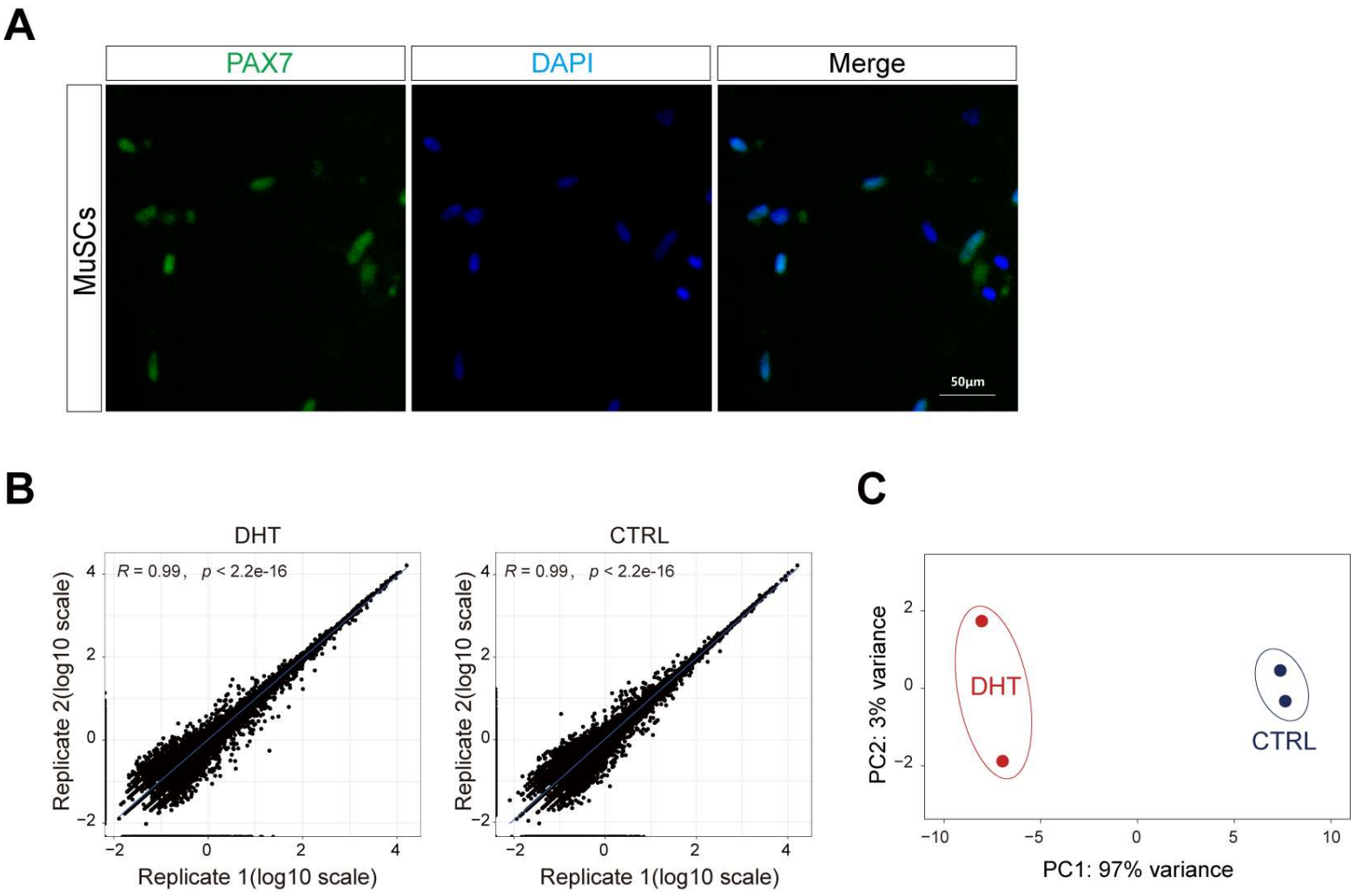
Transcriptome sequencing features of the DHT-treated and control cells. (A) Representative immunofluorescence staining for PAX7 and DAPI in muscle stem cells (MuSCs). (B) Reproducibility assessment of gene expression from two RNA-seq replicates in scatter plot. (C) Principal component analysis (PCA) of the RNA-seq data.

**Figure S3.**
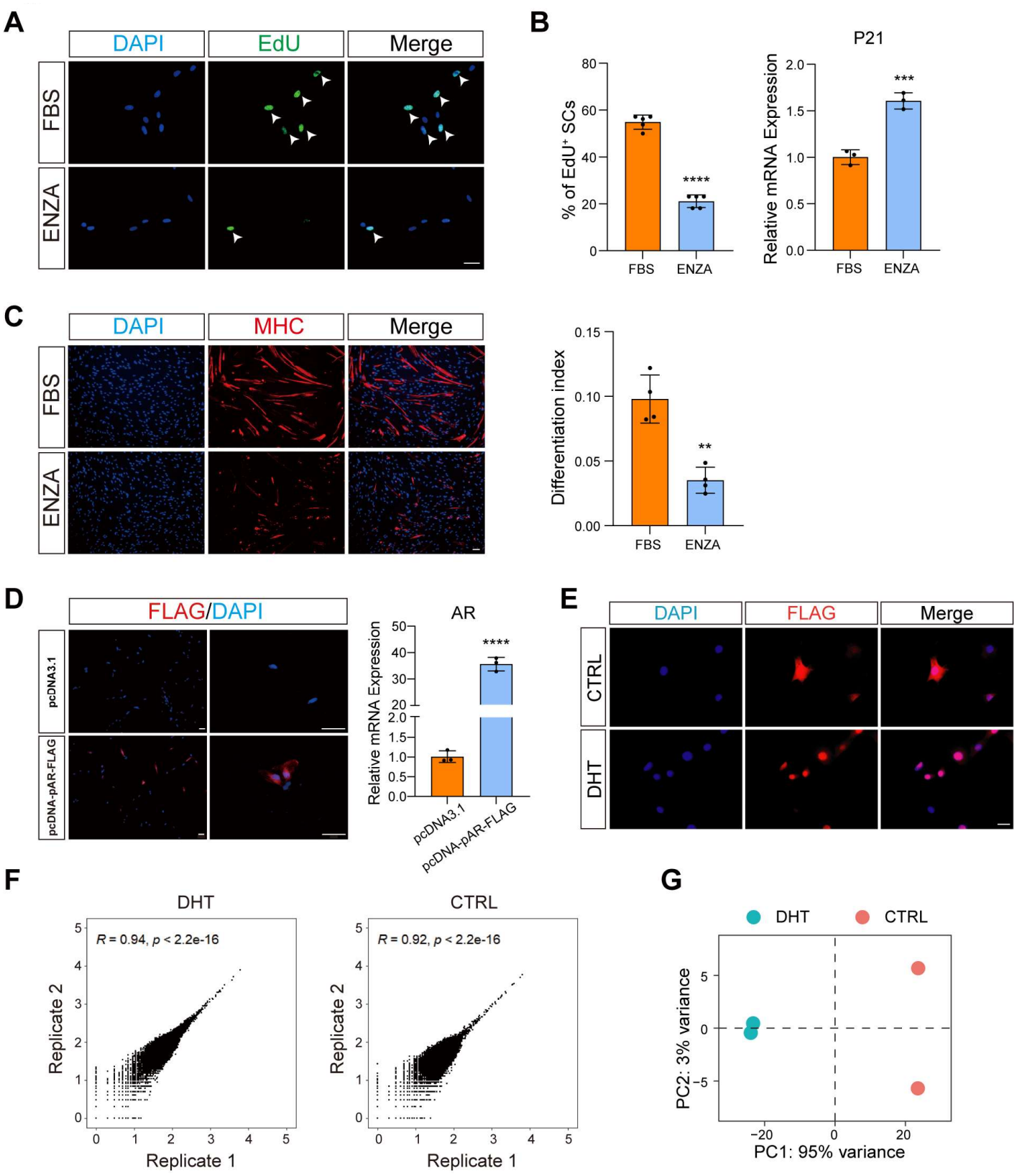
Androgen receptor (AR) was required for muscle stem cell proliferation and differentiation. (A) EdU staining in muscle stem cells 2 days after enzalutamide (ENZA) treatment. Scale bar, 20μm. Arrowheads indicate the EdU+ muscle stem cells. (B) Quantification of EdU+ muscle stem cells (left) and the mRNA expression of P21 in different groups (right). (C) Immunofluorescence staining for MHC in muscle stem cells 4 days after myogenic differentiation (left). Differentiation index is calculated by MHC cells/ total cells (right). *n*=3 replicates for each group. Data are mean ± s.d. Scale bar, 100μm. (D) Immunofluorescence staining of Flag indicate the expression of AR-Flag fusion protein (left). RT-qPCR to detect the AR expression (right). (E) Immunofluorescence staining of the Flag show that the androgen-activated AR protein was located in the nucleus after DHT treatment. Scale bar, 20μm. (F) Reproducibility assessment of AR ChIP-seq replicates in scatter plot. (G) Principal component analysis (PCA) of the AR ChIP-seq data.

**Figure S4.**
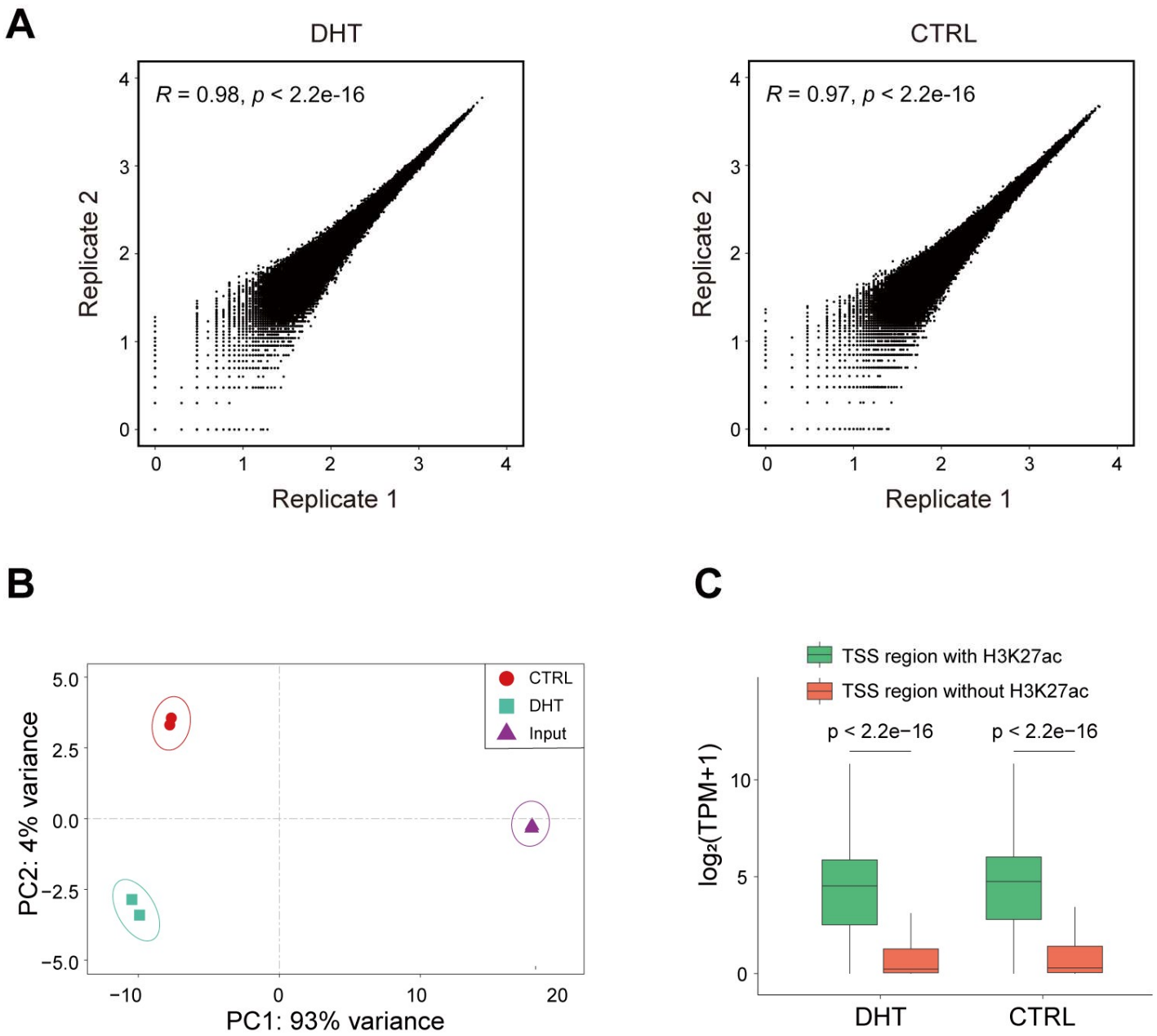
The reproducibility of H3K27ac ChIP-seq data and the positive correlation of H3K27ac deposition with gene expression. (A) Reproducibility assessment of H3K27ac ChIP-seq replicates in scatter plot. (B) Principal component analysis (PCA) of the H3K27ac ChIP-seq data. (C) Effect of the presence or absence of H3K27ac modification at TSS regions on gene expression.

**Figure S5.**
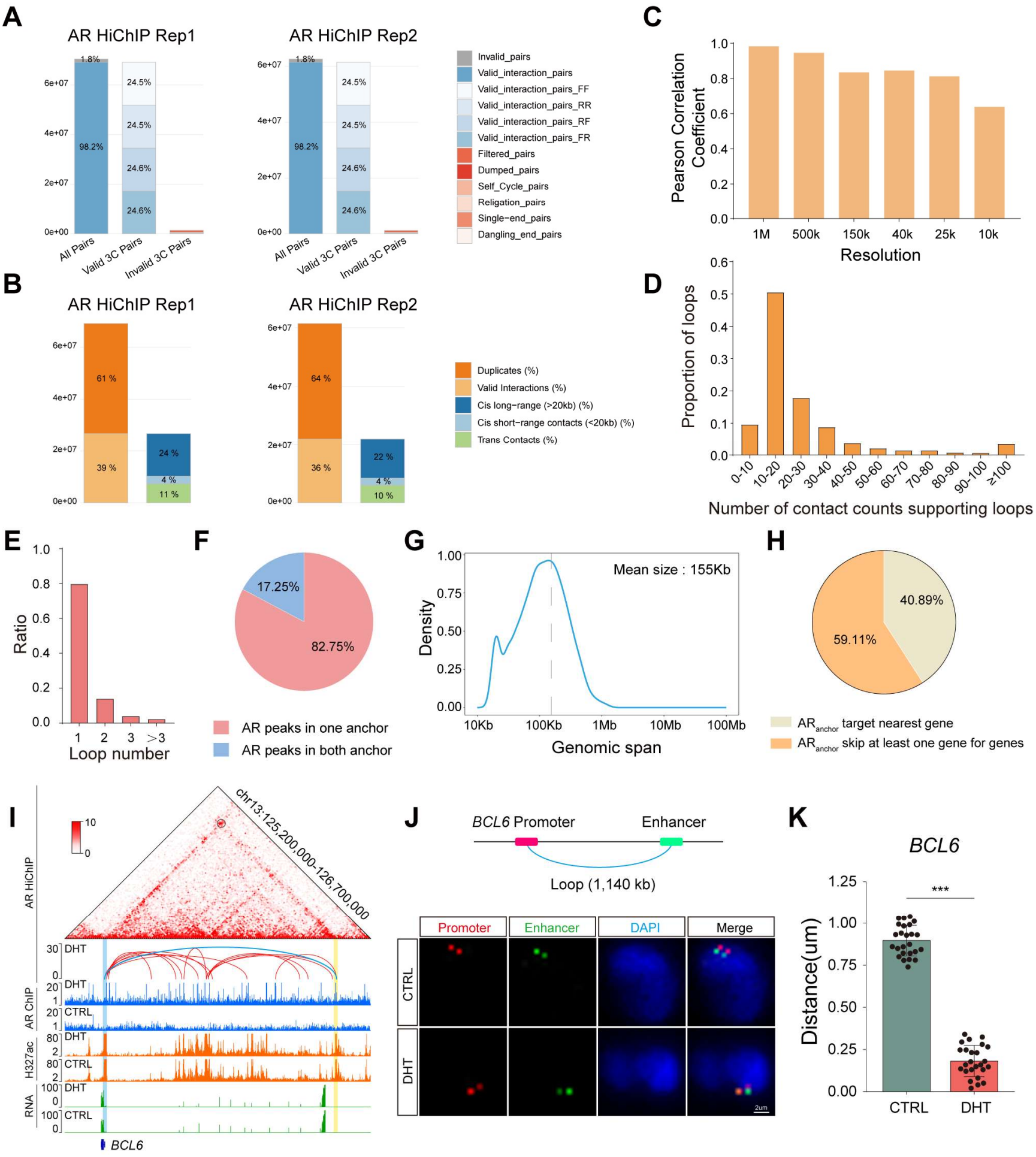
HiChIP data analysis indicate that AR establishes long-range chromatin interactions. (A) Fraction of different types of read pairs identified in each replicate. Note that the majority of the read pairs were valid pairs. (B) The number of unique valid pairs that are cis short-range, cis long-range and trans. Note that most of the interactions are in cis. (C) Correlation analysis between replicates at different resolutions. (D) Bar plot showing the distribution of contact counts supporting each loop. (E) Bar plot showing the ratio of per anchor formed loop numbers. (F) Pie chart showing the percentage of the loops that have one anchor or both anchors with AR binding peaks. (G) The genomic span distribution of AR-mediated loops. (H) Pie chart showing the majority of AR-mediated loops skip the nearest gene to connect distant target genes. (I) Representative tracks showing the *BLC6* locus. The HiChIP contact map, AR-loops and the AR peaks, H3K27ac peaks, RNA expression with and without DHT treatment were shown. Blue area represents promoter region and yellow area represents enhancers. (J) Representative DNA-FISH images showing the *BCL6* promoter and distal enhancer in primary skeletal muscle stem cells cultured under control or DHT-treated conditions. The promoter and enhancer probes are shown in red and green, respectively, and nuclei were counterstained with DAPI. Scale bar, 2 µm. (K) Quantification of the center-to-center distance between the *BCL6* promoter and enhancer FISH signals in control and DHT-treated cells. Data are presented as mean ± SEM. Statistical significance was determined by unpaired two-tailed Student’s t-test. ****p < 0.0001.

**Figure S6.**
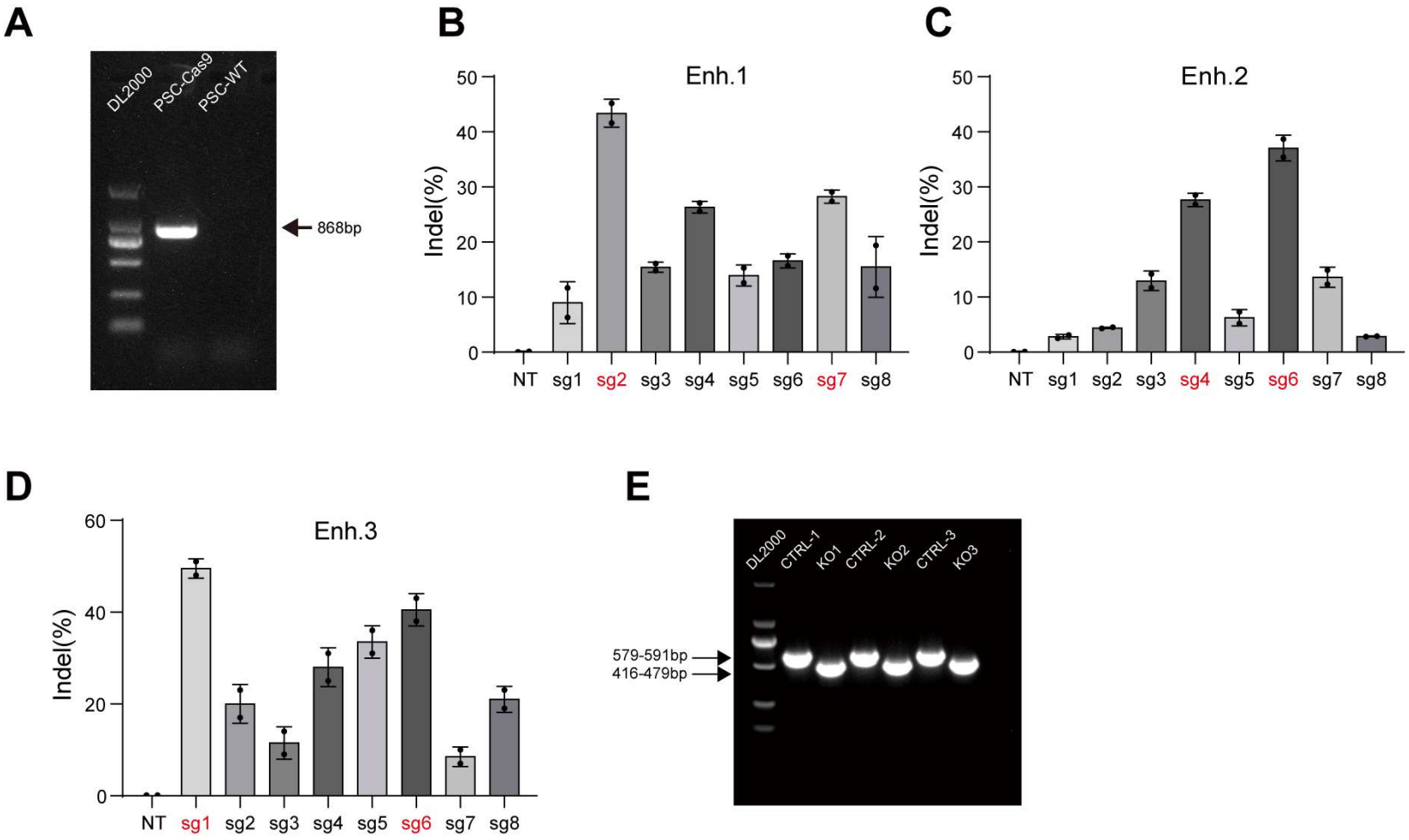
Production of cells with specific AR binding motif deleted. (A) PCR and gel electrophoresis validated the Cas9 expression. (B)(C)(D) Indel ratio caused by single gRNAs via CRISPR. The sgRNA pair used to construct knock out cells were marked by red. (E) PCR and gel electrophoresis validated the deletion of AR binding sequence in knock out cells.

**Figure S7.**
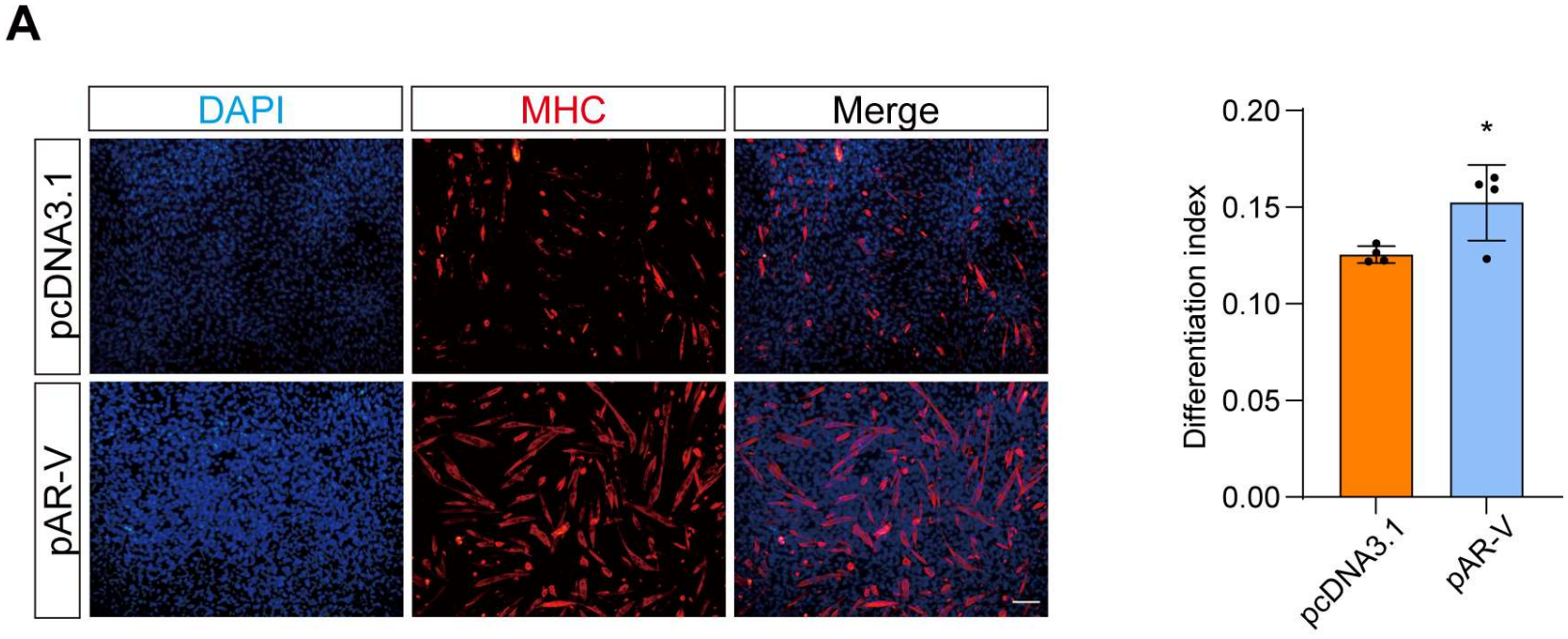
Immunofluorescence staining for MHC in muscle stem cells 4 days after myogenesis (left); scale bar, 100μm. Differentiation index is calculated by MHC cells/ total cells(right). *n*=4 replicate for each group; data are mean ± s.d.

**Figure S8.**
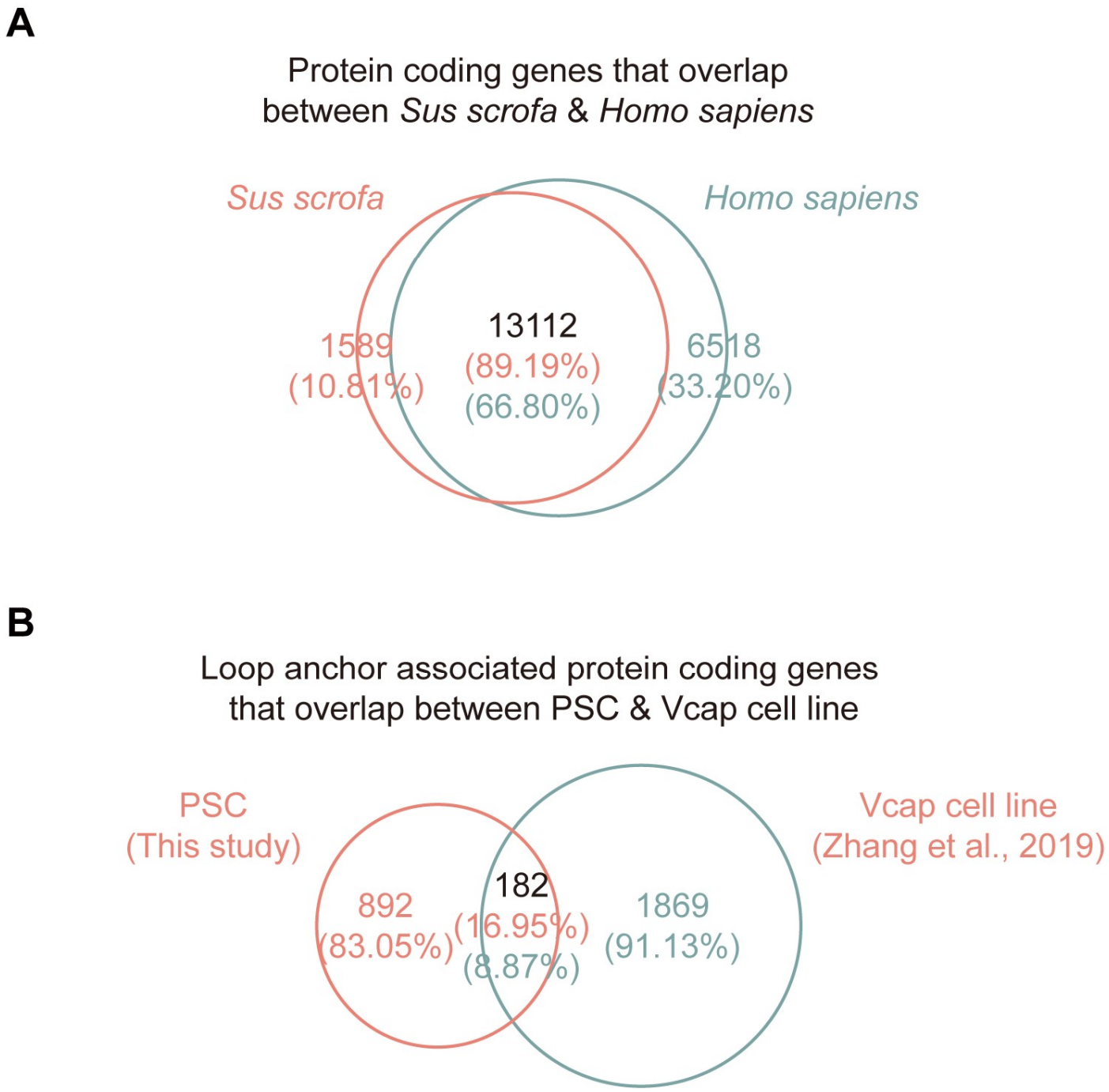
Very few common target genes identified between the muscle and prostate AR-loops. (A) Venn diagram showing the protein-coding genes that overlap between Sus scrofa and Homo sapiens. (B) Venn diagram showing the loop anchor associated protein-coding genes that overlap between PSC and VCaP cell line^25^.

**Table S1.** Summary of BL-HiChIP libraries in this study.

| **Sample** | **DHT-AR-HiChIP-Rep1** | **DHT-AR-HiChIP-Rep2** |
|---|---|---|
| Raw reads | 204051361 | 182899276 |
| GC(%) | 43 | 43 |
| Clean reads | 203306835 | 182223722 |
| Expect PETs | 156349833 | 139939774 |
| Expect both PETs | 31054492 | 30086147 |
| Chim PETs | 353383 | 303391 |
| 1Empty PETs | 125295341 | 109853627 |
| 2Empty PETs | 46474522 | 41862951 |
| Valid PETs | 128132344 | 114436709 |
| Bridge Linker(%) | 63 | 63 |
| Total_pairs_processed | 128132344 | 114436709 |
| Unmapped_pairs | 1350886 | 1231202 |
| Low_qual_pairs | 33538289 | 29958381 |
| Unique_paired_alignments | 70365962 | 62584024 |
| Multiple_pairs_alignments | 0 | 0 |
| Pairs_with_singleton | 22877207 | 20663102 |
| Low_qual_singleton | 0 | 0 |
| Unique_singleton_alignments | 0 | 0 |
| Multiple_singleton_alignments | 0 | 0 |
| Reported_pairs | 70365962 | 62584024 |
| Dangling_end_pairs | 43788 | 31315 |
| Religation_pairs | 215888 | 194805 |
| Self_Cycle_pairs | 334464 | 292705 |
| Single-end_pairs | 0 | 0 |
| Filtered_pairs | 695488 | 590149 |
| Dumped_pairs | 1251 | 1055 |
| Valid_interaction_pairs | 69075083 | 61473995 |
| Valid_interaction_duplicates | 42233258 | 39474825 |
| valid_interaction_rmdup | 26841825 | 21999170 |
| trans_interaction | 7333532 | 6046843 |
| cis_interaction | 19508293 | 15952327 |
| cis/trans ratio | 2.66 | 2.64 |
| cis_shortRange(<20kb) | 2921534 | 2390748 |
| cis_longRange(>20kb) | 16586759 | 13561579 |

**Table S2.** Statistics of the RNA-seq data.

| **Sample** | **Raw read pairs** | **Q30(%)** | **Clean read pairs** | **Unique mapped read pairs** |
|---|---|---|---|---|
| DHT-RNA-Rep1 | 22,145,160 | 92.245 | 21222208 | 19616408 |
| DHT-RNA-Rep2 | 22,496,898 | 92.44 | 21597797 | 19927339 |
| CTRL-RNA-Rep1 | 23,166,563 | 92.47 | 22318027 | 20672738 |
| CTRL-RNA-Rep2 | 22,147,809 | 92.535 | 21334428 | 19693048 |

**Table S3.** Statistics of the ChIP-seq data.

| **Sample** | **Factor** | **Raw read pairs** | **Q30(%)** | **Clean read pairs** | **Unique mapped read pairs** |
|---|---|---|---|---|---|
| DHT-H3K27ac-Rep1 | H3K27ac | 39732918 | 90.72 | 36766728 | 25711086 |
| DHT-H3K27ac-Rep2 | H3K27ac | 36912055 | 90.765 | 33763770 | 19888365 |
| CTRL-H3K27ac-Rep1 | H3K27ac | 35891911 | 91.73 | 33615485 | 23532347 |
| CTRL-H3K27ac-Rep2 | H3K27ac | 46200446 | 91.215 | 42872669 | 27889066 |
| DHT-AR-Rep1 | AR | 43565886 | 93.355 | 42235773 | 12249269 |
| DHT-AR-Rep2 | AR | 57459017 | 93.16 | 55284660 | 15698795 |
| CTRL-AR-Rep1 | AR | 36369597 | 92.58 | 34777913 | 10366489 |
| CTRL-AR-Rep2 | AR | 33481288 | 92.425 | 31994294 | 9340677 |
| Input-Rep1 | - | 33157141 | 92.005 | 32192626 | 22135391 |
| Input-Rep2 | - | 59627073 | 91.91 | 58571353 | 46245896 |

**Table S4.** The antibody used in this study.

| **REAGENT or RESOURCE** | **SOURCE** | **IDENTIFIER** |
|---|---|---|
| Rabbit anti-H3K27AC polyclonal antibody | Abcam | Cat# ab4729; RRID: AB_2118291 |
| Mouse anti-Flag monoclonal antibody | Abclonal | Cat# AE005; RRID: AB_2770401 |
| Mouse anti-MHC monoclonal antibody | DSHB | Cat# MF 20; RRID: AB_2147781 |
| Mouse anti-Pax7 monoclonal antibody | DSHB | Cat# pax7, RRID:AB_528428 |
| Mouse anti-Dystrophin monoclonal antibody | DSHB | Cat# MANDRA11(8B11), RRID:AB_2618144 |
| Rabbit anti-Laminin monoclonal antibody | Merck | Cas# L9393; RRID:AB_477163 |
| Donkey anti-Mouse IgG (H+L) Highly Cross- Adsorbed Secondary Antibody, Alexa Fluor 488 | ThermoFisher Scientific | Cat# A-21202; RRID: AB_141607 |
| Donkey anti-Rabbit IgG (H+L) Highly Cross- Adsorbed Secondary Antibody, Alexa Fluor 555 | ThermoFisher Scientific | Cat# A-31572; RRID: AB_162543 |
| Donkey anti-Mouse IgG (H+L) Highly Cross- Adsorbed Secondary Antibody, Alexa Fluor 555 | ThermoFisher Scientific | Cat# A-31572; RRID: AB_162543 |
| Donkey anti-Rabbit IgG (H+L) Highly Cross- Adsorbed Secondary Antibody, Alexa Fluor 488 | ThermoFisher Scientific | Cat# A-21206; RRID: AB_2535792 |

**Table S5.**
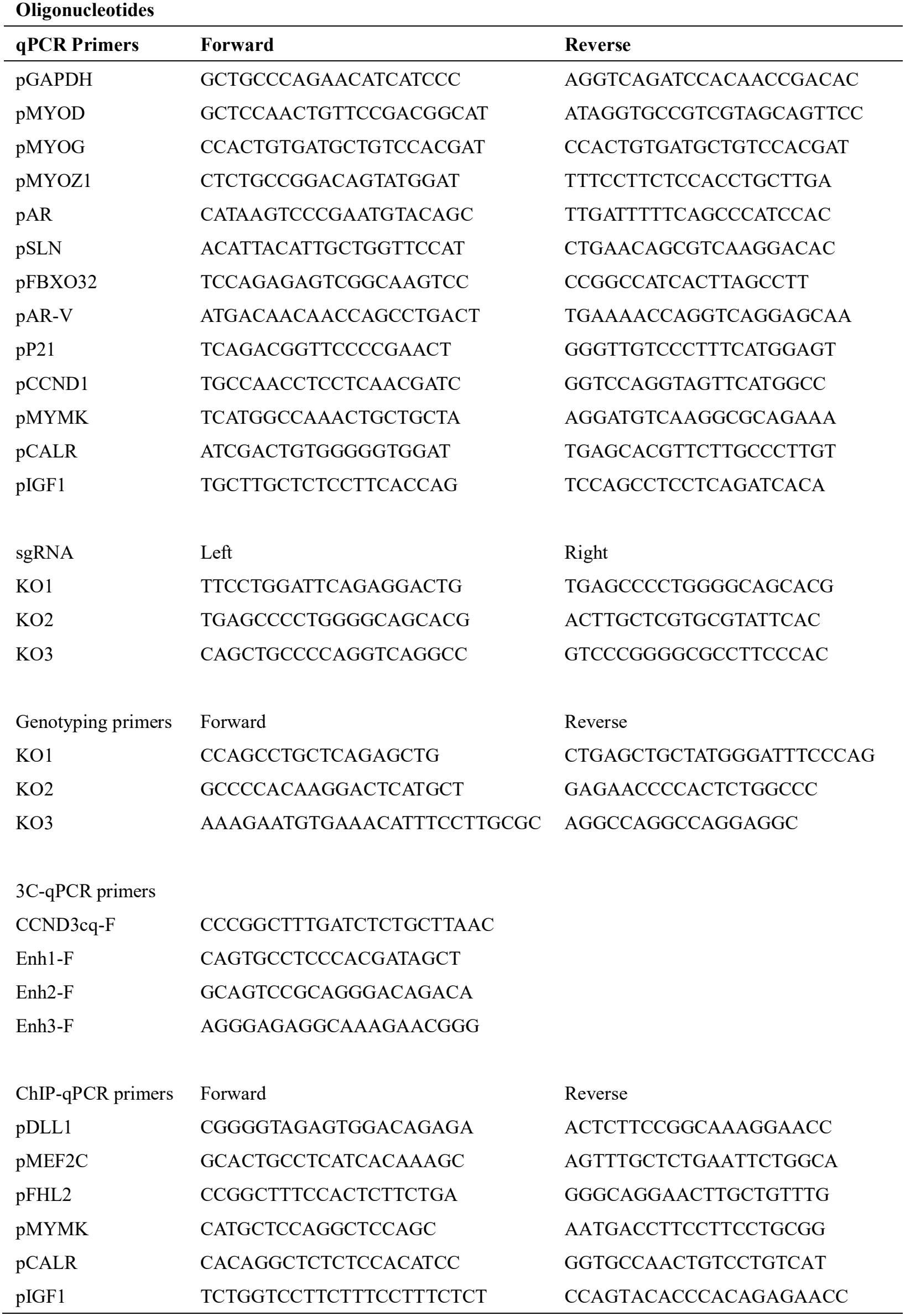
qPCR, sgRNAs, genotyping, 3C-qPCR and ChIP-qPCR primer sets used in this study.

